# Multiplex imaging-guided deep visual proteomics at cohort scale

**DOI:** 10.64898/2026.12.15.774181

**Authors:** Sonja Fritzsche, Jose Nimo, Marvin Sextro, Lukas Ruff, Frederick Klauschen, Simon Schallenberg, Fabian Coscia

## Abstract

Tumor-immune and microenvironmental interactions are spatially organized, yet their exploratory proteomic analysis remains difficult at scale. Deep visual proteomics enables image-guided, cell-type-resolved tissue proteomics, but its integration with centimeter-scale high-plex imaging and cohort-scale tissue microarray (TMA) analyses remains challenging. Here, we present a robust, platform-flexible workflow for multiplex imaging-guided spatial proteomics on laser microdissection slides, building on the openDVP framework. Our approach integrates 28-marker imaging, hematoxylin and eosin staining and ultra-low-input proteomics while minimizing autofluorescence and tissue loss and preserving proteomic integrity. Across 177 tumor cores from 98 patients with lung squamous cell carcinoma, the workflow reproduced clinically relevant spatial architectures and established cellular-neighborhood risk stratification across an independent imaging workflow. Applied to a 4.5-cm² salivary duct carcinoma section, the workflow enabled phenotyping of more than 700,000 cells and guided neighborhood– and single-cell-resolved proteome profiling. Neighborhood-resolved proteomics revealed spatially distinct, therapy-relevant programs, including an AR/HER2-enriched tumor core, a stromal/EMT-associated invasive interface and a proliferative, interferon/checkpoint-associated niche. Together, these advances establish a scalable interface between high-dimensional tissue imaging and discovery proteomics, enabling spatially informed proteome profiling from individual cells and cellular neighborhoods across large tissue areas and clinically annotated cohorts.

## Introduction

The tumor microenvironment shapes cancer progression, therapeutic response and clinical outcome in a spatially organized manner^1^. Interactions among cancer cells, immune infiltrates, stroma and extracellular matrix are often highly localized, motivating spatially resolved molecular profiling for biomarker discovery and therapeutic target identification^2^. Spatial proteomics, in particular, can link cell-state– and microenvironment-dependent protein programs to cellular function, including signaling, immune regulation and treatment vulnerability^3–5^. Until recently, spatial proteomics at single-cell resolution was largely limited to imaging– and antibody-based readouts. Advances in ultrasensitive liquid chromatography-mass spectrometry (LC-MS) workflows now enable exploratory proteomics from few or even single tissue-derived cells^6,7^. Building on this progress, we previously co-developed deep visual proteomics (DVP)^8^, which combines imaging-based cell phenotyping, semi-automated laser microdissection and ultrasensitive LC-MS, thereby bridging the spatial resolution and screening capacity of imaging with the discovery power of MS-based proteomics. More recently, we introduced openDVP as the first open-source framework for implementing and scaling image-guided proteomic workflows in an extensible, Python-based ecosystem^9^. Other studies have demonstrated the value of multiplex imaging-guided DVP for resolving rare cell states and tumor-immune interactions^10,11^. Together, these developments highlight the value of high-dimensional imaging for defining cellular phenotypes and spatial contexts for subsequent exploratory proteome profiling.

However, systematic benchmarking of high-plex imaging on LMD-compatible membrane slides, its effects on downstream proteome measurements and its scalability across large tissue areas and patient cohorts remain limited. Addressing these limitations requires balancing imaging depth and spatial scale with tissue preservation and downstream proteomic sensitivity. Repeated cycles of staining, bleaching and imaging can compromise tissue integrity, increase membrane- and tissue-derived autofluorescence and affect compatibility with ultra-low-input proteomics. These challenges become increasingly important when scaling from selected regions of interest to centimeter-scale tissue sections and cohort-scale imaging, where image quality and tissue integrity must be maintained across large areas and many individual specimens. Tissue microarrays (TMAs) provide an attractive format for the latter because they enable parallel imaging of large patient collections, but their small, spatially separated tissue cores are particularly susceptible to loss during iterative processing. Moreover, reliance on proprietary reagents, specialized instrumentation and platform-specific workflows can limit experimental flexibility, increase costs and hinder broader adoption across laboratories with different microscopy infrastructures. A robust TMA-compatible membrane-slide workflow could therefore bridge cohort-scale spatial phenotyping with subsequent image-guided proteomic interrogation.

Here, we present a multiplex imaging-guided DVP workflow that addresses these major bottlenecks. Building on our openDVP framework, we establish an openly available, vendor-independent, and cost-efficient experimental and computational workflow integrating cyclic multiplex immunofluorescence with up to 28 markers, hematoxylin and eosin staining and exploratory spatial proteomics on membrane slides. This workflow minimizes autofluorescence and tissue loss while maintaining compatibility with deep proteome profiling. We systematically benchmark imaging performance and proteomic compatibility, and demonstrate scalability across 177 tumor cores from 98 early-stage lung cancer specimens. Applied to a 4.5cm² salivary duct carcinoma section, the workflow enabled phenotyping of more than 700,000 cells and neighborhood- and single-cell-resolved proteome profiling, revealing spatially distinct, therapy-relevant tumor and immune-regulatory programs.

Together, these advances establish a scalable experimental interface between high-dimensional tissue imaging and discovery proteomics, spanning from individual cells and cellular neighborhoods to centimeter-scale tissue sections and patient cohorts. Our framework enables systematic investigation of how tissue architecture and local cellular ecosystems shape proteomic states.

## Results

### Optimization of multiplex imaging on laser microdissection slides

To convert multiplex imaging into a routine and cost-efficient front end for deep visual proteomics, we established a robust and platform-flexible cyclic immunofluorescence workflow optimized for FFPE tissue mounted on membrane slides for laser microdissection (**Fig. 1a**). A central challenge is that repeated staining, bleaching and imaging can compromise tissue integrity, increase membrane– and tissue-derived autofluorescence and reduce compatibility with ultra-low-input proteomics. We therefore first optimized membrane handling and cyclic staining to preserve both image quality and downstream proteomic integrity (**Supplementary protocol**).

**Fig. 1.**
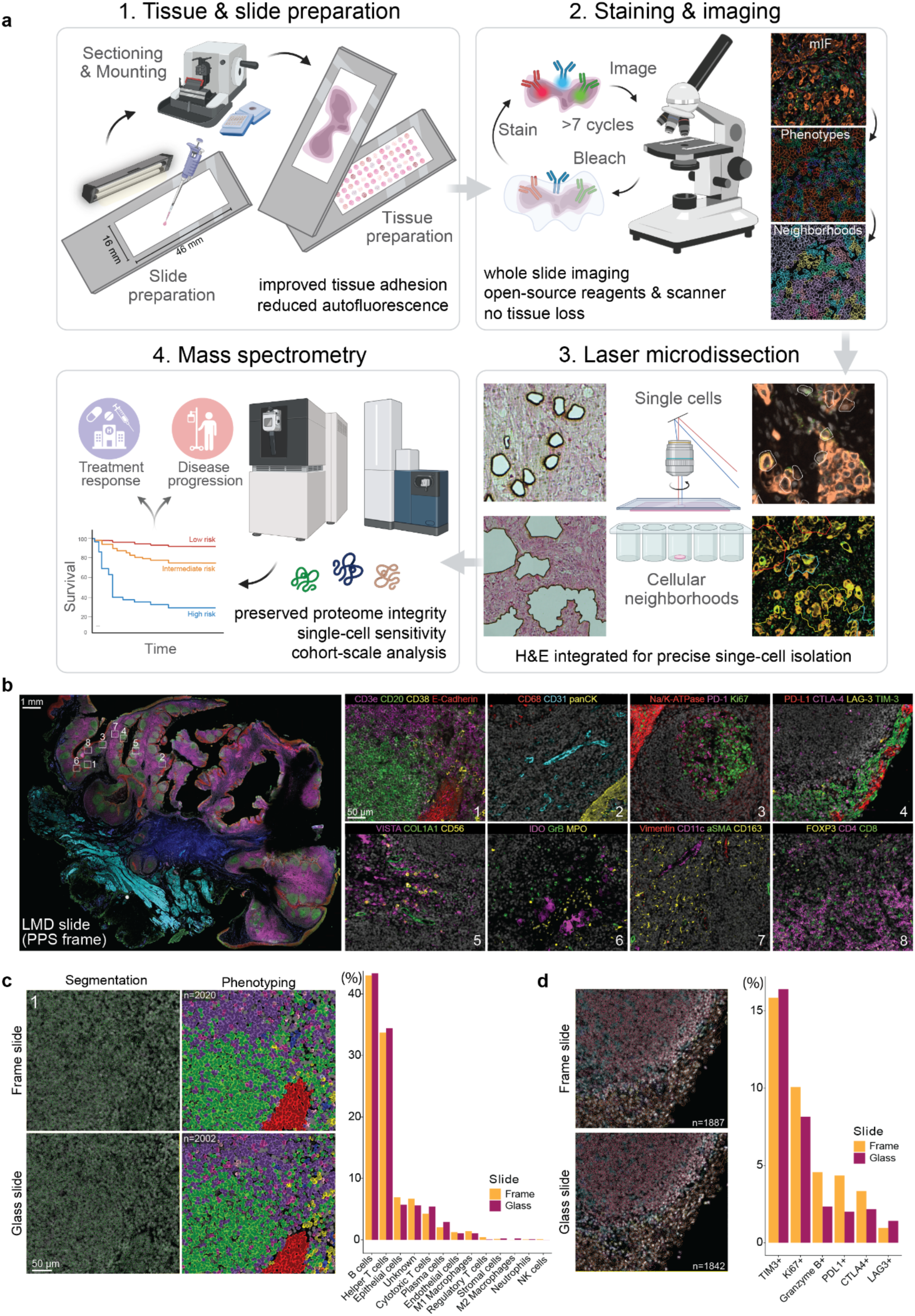
Scalable membrane-slide workflow for multiplex imaging-guided deep visual proteomics. **(a)** Schematic overview of the multiplex imaging-guided deep visual proteomics workflow on membrane slides. The workflow was designed as a scalable, cost-efficient and vendor-independent platform integrating cyclic multiplex immunofluorescence with downstream spatial proteomics. **(b)** Representative images of a 3-µm FFPE human tonsil section processed using the optimized membrane-slide workflow. **(c)** Comparison of automated cell segmentation and phenotyping results obtained from membrane-slide and glass-slide workflows. Similar ROIs were analyzed in these serial sections. **(d)** Comparison of rare cell phenotyping results between workflows, showing similar recovery of major and minor cell populations across adjacent sections. Small differences in cell-type abundance are attributable to local tissue heterogeneity between serial sections. Similar ROIs were analyzed in these serial sections.

As bleaching chemistries, we evaluated two widely used cyclic imaging strategies: IBEX, which removes fluorophore signals by LiBH₄-mediated reduction^12^, and cyclic immunofluorescence (CycIF)^13,14^, which uses H₂O₂-mediated oxidative quenching. To quench unwanted fluorescence from multiple sources, our protocol combines both strategies initially. This dual step efficiently reduces membrane autofluorescence, tissue-derived autofluorescent species (including lipofuscin, fixation artifacts and red blood cells) and antibody-conjugated fluorophores (**Extended Data Fig. 1b**). Because protein reduction is integral to shotgun proteomic sample preparation, and because LiBH₄ alone provided rapid fluorophore removal within a short time frame (i.e., 10-15 minutes) while preserving staining quality, all subsequent bleaching cycles were performed with LiBH₄ alone.

Beyond bleaching, our optimized workflow incorporates several practical improvements in membrane slide handling and image acquisition (**Extended Data Fig. 1a**). We found that pre-exposure of membrane slides to UV- or white light substantially reduced intrinsic membrane autofluorescence, while white light exposure for a minimum of two hours turned out to be most practical (**Extended Data Fig. 1c**). Among several slide pre-coatings tested together with H₂O₂– and LiBH₄-based bleaching, poly-L-lysine facilitated the most reproducible tissue retention (**Extended Data Fig. 1d**). Because prolonged ethanol exposure can compromise membrane integrity, we additionally shortened all ethanol steps during deparaffinization and rehydration and extended antigen retrieval to 40 min at pH 9 to maintain epitope recovery. Tissue autofluorescence was further reduced by sequential H₂O₂ and LiBH₄ treatment together with the TrueView reagent. Because TrueView was primarily developed for workflows using secondary antibodies, whereas our panel relies mostly on primary fluorophore-conjugated antibodies, we adopted its use by shortening the incubation time and diluting the working mix relative to the manufacturer’s instructions (Methods). A microscopy pre-scan was additionally introduced to computationally remove any remaining background signal. To enable reliable and gentle coverslip removal between cycles while minimizing friction-related tissue loss, we integrated a spacer-based coverslip-mounting strategy (**Extended Data Fig. 1e**). Commercial blocking reagents were additionally replaced with a low-cost 3% BSA solution supplemented with Fc-receptor block, which further improved tissue preservation (see Methods). Lastly, all washing and incubation steps were performed with minimal mechanical stress using slow horizontal pipetting and suction-assisted buffer exchange, requiring only 50-100 µL of reagent per slide. To benchmark our optimized staining and imaging protocol, we mounted consecutive 3-µm FFPE human tonsil sections on PPS membrane and standard SuperFrost glass slides and stained them with a 28-marker panel over seven cycles (**Fig. 1b and Extended Data Fig. 1f**); the full marker list is provided in **Suppl. Table 1**. Our optimized membrane slide workflow resulted in highly comparable image quality compared to the glass slide reference, including similar total cell numbers (**Fig. 1c,d**). Deep learning-based segmentation with Cellpose-SAM, followed by feature extraction and cell classification, recovered consistent cell-type proportions across the matched tissue regions. Remaining differences were small (approximately 2-5%) and consistent with expected heterogeneity between adjacent tissue sections, in particular for rare phenotypes (**Fig. 1d**). These results demonstrate that optimized cyclic immunofluorescence on membrane slides enables high-plex spatial single-cell phenotyping with image quality comparable to standard glass-slide imaging, providing a robust foundation for deep visual proteomics applications.

### Cyclic imaging preserves proteome integrity and improves spatial sampling

Having established an optimized cyclic immunofluorescence staining protocol on membrane slides, we next assessed how repeated staining and bleaching cycles affect downstream proteomic measurements. We compared adjacent 5-µm human tonsil sections subjected either to H&E staining alone or to a 20-plex cyclic immunofluorescence panel across five cycles, followed by final H&E staining (**Fig. 2a-c**). Matched regions from epithelium, B cell and T cell-enriched areas were laser microdissected and analyzed on a Bruker timsTOF Ultra 2 mass spectrometer with an Evosep Whisper-Zoom 40SPD gradient. We collected microregions of 50,000 µm^2^ and acquired 18 imaging-guided proteomes in total. CycIF-treated samples yielded, on average, 8% fewer protein identifications than H&E-only controls. To investigate the origin of this reduction, we first assessed whether antibody accumulation across repeated staining cycles interfered with precursor identification. Although IgG-derived signals increased with each staining cycle (**Extended Data Fig. 2a**), the summed intensity accounted for less than 0.04% of the total precursor signal. Moreover, precursor identifications remained stable across the five staining cycles, with approximately 37,000 precursors per measurement (**Extended Data Fig. 2b**). This indicated that antibody accumulation was unlikely to account for the reduced proteome coverage. Instead, we observed a global reduction in MS2 signal intensity in CycIF-treated samples, which was reproducible across two common sensitive MS platforms (Bruker timsTOF Ultra 2 and Orbitrap Astral platforms, **Extended Data Fig. 2c**). This signal reduction preferentially affected the identification of low-abundance precursors (**Extended Data Fig. 2d**), suggesting that repeated staining, washing and bleaching primarily reduces analytical sensitivity rather than introducing substantial proteome-wide bias. Consistent with this interpretation, the relative representation of proteins assigned to major cellular compartments remained largely unchanged (**Fig. 2d**), and overall proteome depth remained still high. After missing value filtering, we quantified an average of 5,673 proteins across the sampled cell types (**Fig. 2e**), and a total of 7,941 and 7,848 proteins on the timsTOF Ultra 2 and Orbitrap Astral platforms, respectively (**Extended Data Fig. 2e**). Thus, despite a modest reduction in analytical depth, cyclic multiplex imaging remained compatible with deep tissue proteome profiling.

**Fig. 2.**
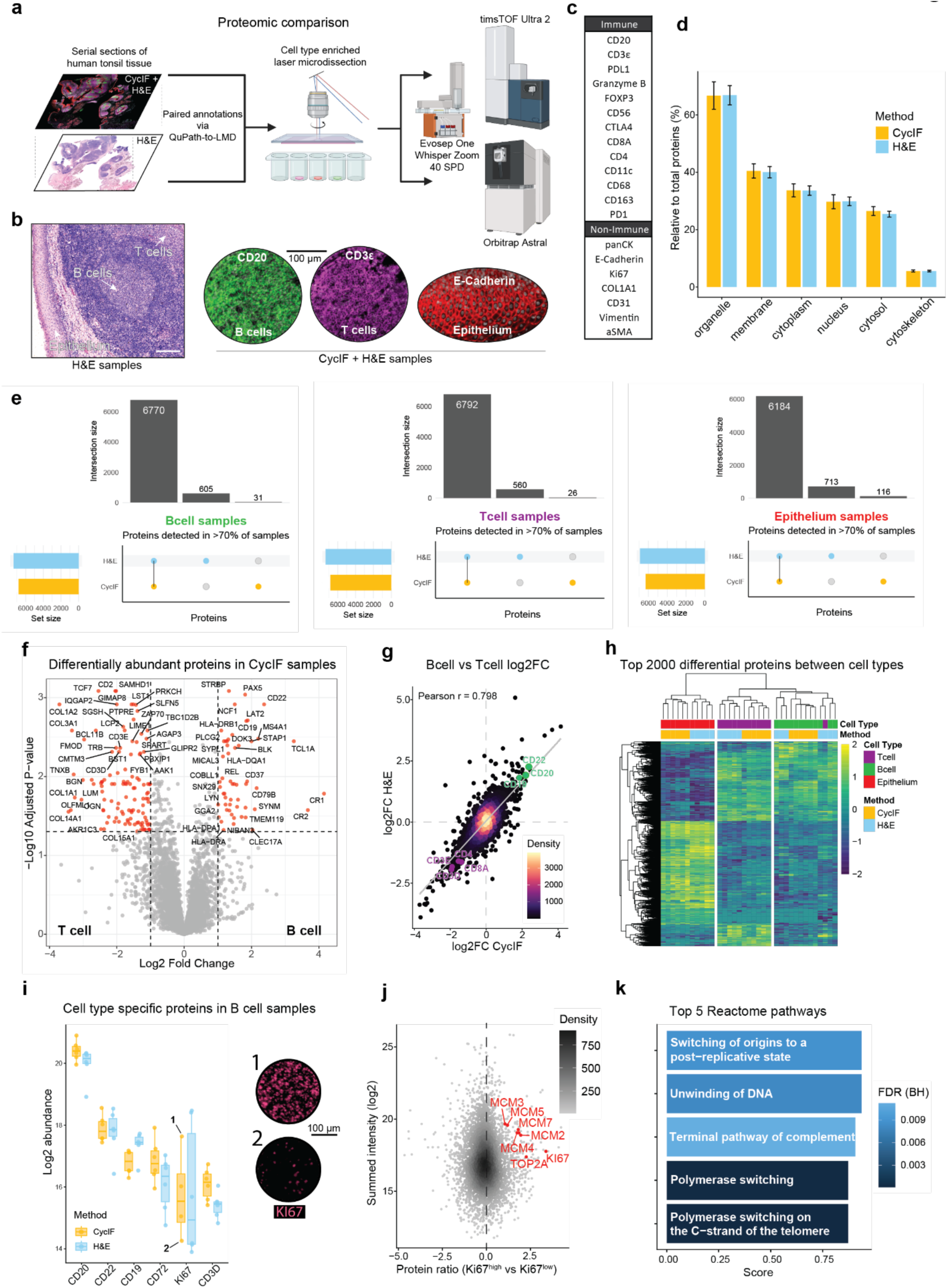
Cyclic immunofluorescence preserves cell-type specific proteomes and resolves within-group biological states. **(a)** Paired serial sections of human FFPE tonsil tissue stained by cyclic immunofluorescence and/or H&E were laser microdissected and analyzed by LC–MS-based proteomics. **(b)** Samples were collected from the epithelium, as well as from regions within and outside germinal centers, to enrich for B cells and T cells. n = 6 per region. **(c)** The cyclic immunofluorescence marker panel comprised 20 antibodies stained over five cycles. **(d)** Mean proportion of protein identifications annotated to selected Gene Ontology cellular compartments in H&E- and CycIF-stained samples. Error bars indicate s.d. across samples. Differences between staining methods were assessed for each compartment using a two-sided Wilcoxon rank-sum test with Benjamini–Hochberg correction; no compartment showed a significant difference. Cytosol: W = 232, P = 0.0095, adjusted P = 0.057. Nucleus: W = 186, adjusted P = 0.43. Cytoplasm: W = 186, adjusted P = 0.43. Membrane: W = 197, adjusted P = 0.43. Organelle: W = 181, adjusted P = 0.44. Cytoskeleton: W = 169, adjusted P = 0.61 **(e)** Upset plots of cell type–enriched samples showing that most identified proteins overlap between both staining methods. **(f)** Volcano plot showing differential protein abundance between T cell–enriched and B cell–enriched samples stained by cyclic immunofluorescence. Differential abundance was assessed using a two-sided Welch’s t-test for 6 samples per group. Red dots indicate proteins with a log2 fold change < −1 or > 1 and FDR (BH) < 0.05. **(g)** Log2 fold changes between T cell– and B cell–enriched samples correlate well between both staining methods. Log2 fold changes were derived from Fig. 2f and Extended Fig. 2f. Pearson r = 0.798, 95% CI 0.789–0.807, n = 6,131 proteins, df = 6,129, P < 2.2 × 10⁻¹⁶. **(h)** Hierarchical clustering of the top 2,000 differentially abundant proteins, filtered to the 50% most variable proteins and identified by one-way ANOVA. Samples primarily cluster by cell type rather than staining method. **(i)** Log2 abundances of cell type-specific markers in B cell–enriched samples showed greater variation in H&E-stained samples than in cyclic immunofluorescence-stained samples. Images in the right panel show marked differences in Ki67 staining, consistent with the mass spectrometry results. **(j)** Proteomic comparison of the Ki67^high^ and Ki67^low^ B cell–enriched CycIF samples highlighted in (i). Proteins are plotted by log₂ abundance ratio (Ki67^high^ versus Ki67^low^) against summed intensity. Replication-associated proteins (including MCM complex subunits, TOP2A and MKI67) are enriched in the Ki67-high sample. This comparison is based on two individual regions and is shown as an illustrative example of imaging-resolved within-group heterogeneity. **(k)** One-dimensional enrichment analysis of the Ki67^high^ sample identified replication-related Reactome pathways as the top enriched pathways.

We next asked whether cell-type specific proteomic programs were preserved in CycIF treated samples. Differential abundance analysis between T and B cell-enriched regions identified 170 significantly abundant proteins after CycIF and 50 after H&E-only staining, including bona-fide cell type markers such as CD3D/E, CD22, and CD19 (**Fig. 2f**, **Extended Data Fig. 2f**). The higher number of significant proteins detected after CycIF, 170 *vs.* 50, likely reflected the improved biological resolution provided by multiplex imaging, enabling more precise ROI annotation prior to proteomics compared to morphology guidance (i.e., H&E based) alone. Consistently, pathway enrichment analysis recovered the expected cell type-specific molecular programs, with T-cell receptor and B-cell receptor signaling among the most enriched pathways (**Extended Data Fig. 2g**). Log₂ fold changes between B cell- and T cell-enriched samples correlated well across the two staining methods (Pearson *r* = 0.8; **Fig. 2g**), as did mean total protein quantities (Pearson’s *r* = 0.96; **Extended Data Fig. 2h**). Hierarchical clustering of the top differentially abundant proteins grouped proteomes primarily by cell type rather than staining method (**Fig. 2h**). Among the CycIF panel proteins, 14 of the 20 stained markers were also quantified by proteomics across a similar abundance range in both workflows (**Extended Data Fig. 2i**), whereas the remaining markers (CD68, ACTA2, CTLA4, Granzyme B, PD-L1 and FOXP3) were not expected to be present across all sampled tonsil compartments, consistent with the imaging data.

Beyond preserving cell type-specific proteomic programs, multiplex imaging clearly improved ROI definition and resolved within-group heterogeneity. Cell type-specific marker abundances were generally less variable among CycIF-defined B cell- and T cell-enriched regions than among corresponding H&E-defined regions (**Fig. 2h and Extended Data Fig. 2i**). Moreover, multiplex imaging revealed marked differences in Ki67 positivity between two CycIF-defined B cell-enriched samples (**Fig. 2i**), providing an opportunity to test whether imaging-detected proliferative heterogeneity is reflected at the global proteome level. Consistent with the higher Ki67 signal, proteomic comparison of these regions revealed significantly increased abundance of replication-associated proteins in the Ki67-high sample, and Reactome enrichment identified DNA replication pathways among the top enriched terms (**Fig. 2j, k**).

Together, these results demonstrate that multiplex imaging-guided proteomics preserves cell-type-specific proteomic signatures while enabling more precise ROI annotation and revealing biologically meaningful heterogeneity within phenotypically defined cell populations that remains unresolved by H&E-guided sampling alone.

### Cohort-scale multiplex imaging on membrane slides recapitulates prognostic spatial tumor architecture

To extend our workflow to cohort-scale profiling, we next investigated its compatibility with tissue microarrays (TMAs), which enable the parallel analysis of tens to hundreds of tissue specimens under standardized experimental conditions while minimizing tissue consumption and processing time^15^. Multiplex imaging of TMAs on laser microdissection-compatible membrane slides, however, introduces additional technical challenges. The small tissue area of individual cores increases their susceptibility to partial or complete tissue loss during repeated staining, washing and bleaching cycles, and robust downstream image analysis requires uniform focus and fluorescence signal across all cores of the array.

The clinical relevance of TMA-based spatial profiling was recently demonstrated by Schallenberg et al. ^16^ in a retrospective, bicentric cohort of 1,168 patients with non-small cell lung cancer (NSCLC). Combining 12-marker multiplex immunofluorescence imaging with AI-driven image analysis, the authors identified 43 cellular phenotypes organized into ten cellular neighborhoods in lung adenocarcinoma (LUAD) and lung squamous cell carcinoma (LUSC). Integrating cellular neighborhood information with conventional UICC staging improved prognostic risk stratification, with relative improvements of 47% in LUSC and 14% in LUAD, and identified high-risk patients who may be undertreated based on staging alone.

Building on this dataset, we selected four TMAs from the original cohort, comprising 177 tissue cores from 98 patients with LUSC, to assess the reproducibility of spatial tumor architecture across independent experimental settings (**Fig. 3a,b**). The two datasets were generated in independent laboratories, at different time points, by different operators and using distinct staining protocols, microscopy platforms and slide types. This comparison therefore provided a stringent test of whether our open-source, membrane-slide-compatible imaging workflow recapitulates previously established spatial tissue features and their prognostic associations.

**Fig. 3.**
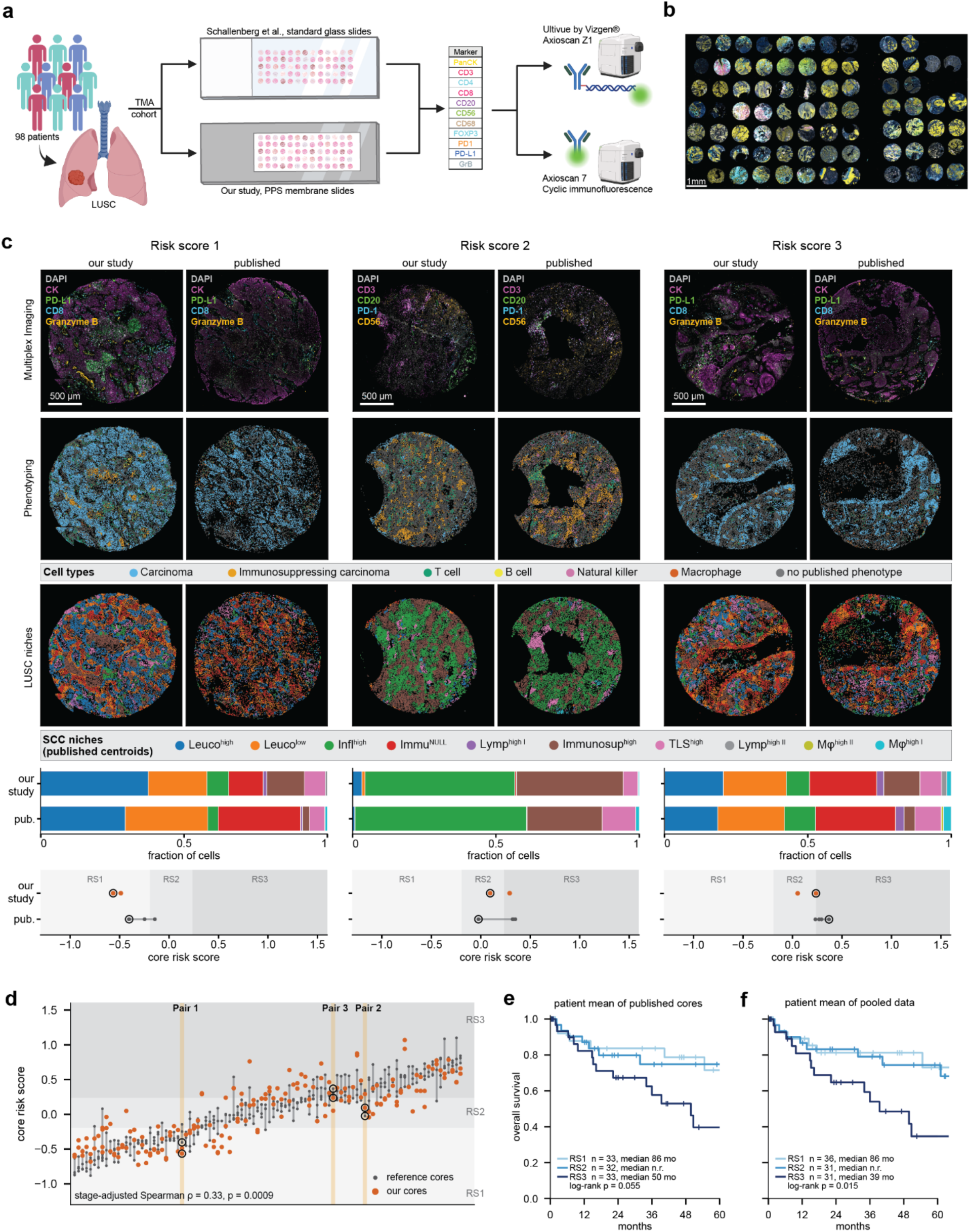
Cohort-wide imaging on membrane slides identifies previously described niches and resolves similar risk scores. **(a)** Study design. Serial sections of a lung squamous-cell carcinoma (LUSC) tissue microarray (TMA) from 98 patients were stained with the same 12-plex panel as described by Schallenberg et al. in 2015^16^. Their study used Ultivue chemistry on standard glass slides, imaged on a Zeiss Axio Scan Z1. This study used cyclic immunofluorescence (CycIF) on PPS membrane slides, imaged on a Zeiss Axio Scan 7. **(b)** Overview of one TMA section on a PPS membrane frame slide after cyclic immunofluorescence. **(c)** Representative paired cores with matching assigned risk scores (RS) 1–3. For each RS, one core from this study is shown next to the respective published Ultivue core from the serial section. Top: multiplex overlay (markers as labeled). Middle: cell phenotypes assigned with the published marker-combination map (grey, combinations without a published phenotype). Bottom: LUSC niches assigned with the published squamous-cell carcinoma (SCC) centroids (niches 1–10). Stacked bars show the fraction of cells per niche in each core. **(d)** Core-level risk scores for the 98 patients, ordered by the median published-core score. Grey, published Ultivue cores (per-patient mean; error bars, cores from the same patient); orange, new CycIF spots after quantile mapping onto the published score distribution. Horizontal bands mark RS1–RS3. **(e)** Kaplan–Meier overall survival using the patient-level mean of published cores only, split into RS tertiles (RS1 n = 33, RS2 n = 32, RS3 n = 33). Two-sided log-rank P = 0.055. **(f)** As in **e**, using the patient-level mean of pooled published and quantile-mapped CycIF cores (RS1 n = 36, RS2 n = 31, RS3 n = 31). Two-sided log-rank P = 0.015.

Together with the reference cores from the original study, the newly imaged cores allowed a direct comparison of spatial tissue features within the same 98 patients (41 UICC stage I, 35 stage II, 21 stage III and one stage IV). Notably, the twelve marker-specific expression classifiers, cellular phenotype definitions and neighborhood prototypes established in the original study were directly transferable to the new imaging data, enabling cell phenotyping and assignment to the ten previously defined LUSC cellular neighborhoods without model retraining.

Side-by-side comparison of matched tissue cores revealed similar marker staining patterns, cellular phenotype distributions and neighborhood compositions in both workflows across all three prognostic risk groups (**Fig. 3c**). After quantile mapping, patient-level risk scores derived from the newly imaged cores recapitulated the overall distribution of the reference risk scores (**Fig. 3d**) and correlated significantly with them after adjustment for UICC stage (partial Spearman ρ = 0.33, 95% confidence interval (CI) = 0.14-0.50, p < 0.001). Risk group assignments differed for a subset of patients, consistent with sampling variability arising from the three-dimensional organization of cellular neighborhoods (**Extended Data Fig. 3a, b**).

To assess reproducibility at different levels of spatial information, we compared marker expression, cellular phenotype abundance and neighborhood composition between the two datasets (**Extended Data Fig. 3a, b**). Across patients, 25 of 28 features were significantly correlated (FDR < 0.05). Agreement was particularly strong for lymphocyte-associated markers, including CD8 (Spearman ρ = 0.84, 95% CI 0.76-0.90), CD4 (ρ = 0.67, 95% CI 0.53-0.78) and granzyme B (ρ = 0.67, 95% CI 0.55-0.78), whereas CD56 (ρ = 0.07) and PD-1 (ρ = 0.10) showed no significant correlation. All six major cellular phenotypes (ρ = 0.31–0.40) and nine of the ten cellular neighborhoods (ρ = 0.22-0.61) were significantly correlated, with the strongest agreement for neighborhood 4 (ρ = 0.61, 95% CI 0.44-0.75).

Finally, we asked whether the prognostic information of the original study was retained when the membrane-slide data were included. In the 98-patient subset, risk groups derived from the reference cores alone showed the survival stratification of the original study (log-rank p = 0.055, **Fig. 3e**), with a median overall survival of 50 months in the high-risk group and 86 months in the low-risk group (not reached in the intermediate-risk group). Pooling the newly imaged cores with the reference cores yielded a significant separation of the risk groups (log-rank p = 0.015, **Fig. 3f**). In summary, our workflow reproduced the marker patterns, cellular neighborhoods and risk scores established on glass slides without model retraining, and pooling both datasets strengthened prognostic stratification of the original study. Prognostically relevant spatial architecture can thus be mapped directly on laser microdissection-compatible slides and coupled to downstream proteomics.

### Membrane-slide multiplex imaging preserves clinically relevant spatial tumor organization

Building on our finding that CycIF-guided sampling improves the biological resolution of exploratory proteomics, we next investigated whether large-area multiplex imaging could systematically identify phenotypically distinct tumor and microenvironmental niches for downstream proteomic characterization. We applied our immuno-oncology focused 28-marker panel to a whole FFPE tissue section of salivary duct carcinoma (SDC) with a tissue area of 4.5 cm^2^ (∼3×1.5 cm maximal extent; **Extended Data Fig. 4a-b**). SDC is a rare and aggressive malignancy frequently characterized by androgen receptor (AR) expression and HER2 overexpression^17^. Despite an immune-infiltrated microenvironment^18^, responses to available immune checkpoint inhibitors are modest^19^. This provided an opportunity to investigate spatial tumor heterogeneity and its associated microenvironmental organization within a single large tissue section.

Following deep-learning based cell segmentation using Cellpose-SAM^20^, incorporating nuclear and selected membrane markers (Methods), we identified 736,593 cells, which were assigned to 379 phenotype labels (cell type and state) based on marker expression and morphological features (**Fig. 4a-d**). These annotations resolved major epithelial, immune and stromal populations and revealed their heterogeneous distribution across the tissue. Among annotated cells, stromal cells expressing COL1A1 and/or ACTA2 were most abundant (21.7%), followed by panCK⁺/E-cadherin⁺ carcinoma cells (16.7%), CD4⁺ T lymphocytes (6.8%) and CD163⁺ macrophages (6%). H&E image analysis confirmed the malignant phenotype of the annotated epithelial cells within the profiled tissue regions (**Extended Data Fig. 4c).**

**Fig. 4.**
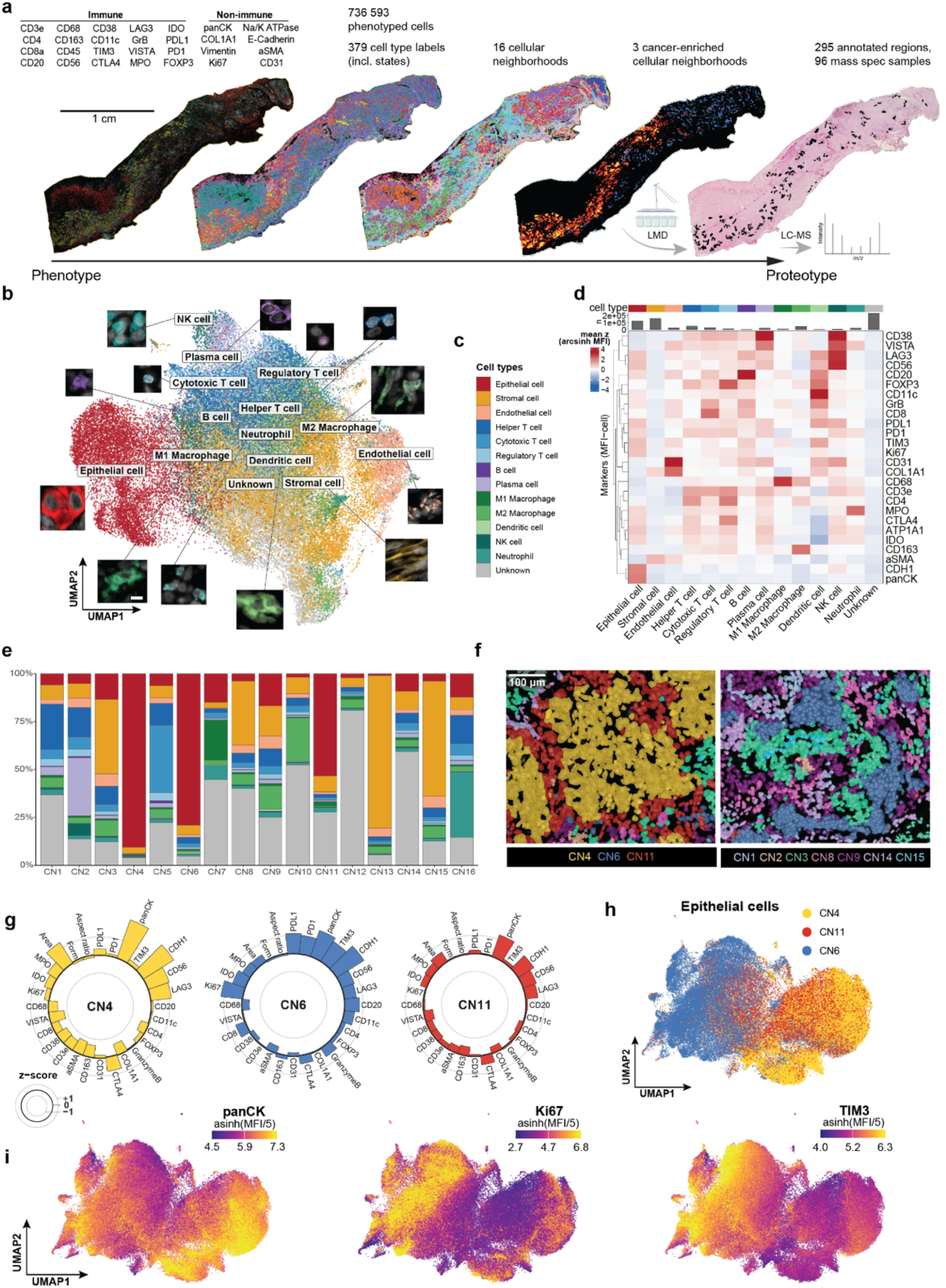
CycIF resolves phenotypically distinct tumor niches for spatially guided proteomic profiling. **(a)** Workflow for CycIF-guided deep visual proteomics on a whole FFPE salivary duct carcinoma section. A 28-marker cyclic immunofluorescence panel was used for cell phenotyping, definition of 16 cellular neighborhoods, and selection of three cancer-enriched neighborhoods (CN4, CN11 and CN6) for laser microdissection and LC–MS analysis of minibulk samples (∼200–250 cell contours). **(b)** UMAP of all phenotyped cells colored by major cell type, embedded from per-cell mean fluorescence intensities (MFIs) of the marker panel and morphology features (cell area, circularity/form and aspect ratio). Representative images are shown for major lineages. Scale bar, 10 µm. **(c)** Color key for cell types in (b) and (e). **(d)** Mean marker expression (arcsinh-transformed MFI, z-scored) across cell types. **(e)** Cell-type composition of all 16 CNs. **(f)** Tissue maps of the three cancer-enriched CNs (CN4, CN6, CN11). **(g)** Feature profiles of CN4, CN6 and CN11. Bars show mean z-scores within each CN for the same marker MFIs and morphology features; rings mark z = −1, 0 and +1. **(h)** UMAP of epithelial cells only (defined by marker MFIs and morphology features), colored by CN4 / CN11 / CN6 or other (grey). **(i)** Same epithelial embedding colored by panCK, Ki67 and TIM-3 intensity (asinh(MFI/5)).

Together, these results demonstrate the feasibility of high-dimensional single-cell phenotyping on membrane slides across a centimeter-scale tumor specimen (**Extended Data Fig. 4d,e**). Comparing Ki-67 positivity across all cell types further showed that carcinoma cells were the most proliferative phenotype, followed by regulatory T cells to a lesser extent (**Extended Data Fig. 4f**).

To resolve how these phenotypes were spatially organized, we performed cellular neighborhood (CN) analysis based on the composition of each cell’s local microenvironment using a k-nearest-neighbor approach (Methods). We identified 16 recurring cellular neighborhoods (CNs) with distinct cellular compositions and spatial distributions (**Fig. 4e-f, Extended Data Fig. 4g**). Among them, CN4, CN6 and CN11 represented three prominent carcinoma ecosystems that together encompassed approximately 61.4% of all annotated carcinoma cells. Imaging-based dimensionality reduction (umap) of all carcinoma cells (panCK⁺ and/or E-cadherin⁺) revealed two major clusters, predominantly associated with CN4 and CN6, whereas cells from CN11 were distributed across both clusters (**Fig. 4g,h**). These findings underscore that spatial neighborhood identity captures aspects of tumor organization that are not represented by marker expression and morphology alone. Closer examination of these neighborhoods revealed that cells in CN4 predominantly formed dense clusters of large tumor cells constituting the tumor core, whereas CN11 represented the interface between the tumor core and the surrounding tumor microenvironment (TME). In contrast, CN6 carcinoma cells occurred in smaller clusters or as individual cells interspersed within the TME (**Fig. 4e-h**). Comparison of marker expression highlighted marked differences in pan-cytokeratin, Ki-67 and TIM-3 abundance across the three neighborhoods, indicating phenotypic heterogeneity among tumor cells occupying different spatial niches (**Fig. 4g,i)**.

### Neighborhood-resolved proteomics reveals spatially heterogeneous therapeutic targets and immune-regulatory programs

To characterize the three tumor niches identified by multiplex imaging (**Fig. 4**), we performed laser microdissection of 90 microregions (50,000 µm², 3 µm section thickness, approx. 50-100 cells), including 34 regions from CN4, 33 regions from CN11 and 23 from CN6 (**Fig. 5a**). On average, we quantified 5,869 proteins per sample, with highly comparable proteome depth across neighborhoods and between single- and multiple-shape collections (**Extended Data Fig. 5a**). PCA clearly separated the three neighborhoods, with CN4 and CN6 exhibiting the most distinct proteomes and CN11 occupying an intermediate position (**Fig. 5b**), consistent with the underlying imaging data (**Fig. 4h**). Because CN4 and CN6 were predominantly composed of epithelial cells (90.6% and 78.9%, respectively), whereas CN11 contained larger stromal and immune fractions (**Fig. 4e**), we analyzed whether the observed proteomic differences primarily reflected cellular composition or additional neighborhood-associated tumor-cell states. We performed variance partitioning across individual proteins to model the individual contributions of neighborhood identity, spatial position, non-tumor cell composition (i.e., stromal, myeloid, lymphoid and endothelial cells) and LMD sampling strategy (single versus multiple shapes). Proteins were assigned to the factor explaining the largest proportion of variance (R²), provided that the full model explained at least 10% of the variance and the factor contributed at least 2% uniquely. Using these criteria, we found that 3,888 proteins were primarily associated with neighborhood identity, compared with 1,348 proteins that traced with spatial position and 478 with non-tumor cell presence within the sampled ROIs (**Fig. 5c**). Thus, neighborhood identity captured substantial proteomic variation beyond that explained by measured cellular composition and spatial position. To confirm this and to determine whether these neighborhood-associated differences were also detectable within individual tumor cells (i.e., 5 µm slice of a cell), we performed an additional experiment applying single-cell DVP ^21^ for each of the three tumor-enriched neighborhoods. After quality control filtering (Methods), 41 single-cell proteomes were retained, including 33 carcinoma cells comprising 11 cells from CN4, 15 from CN6 and 7 from CN11. Consistent with the neighborhood-level proteomes (50-100 cells per measurement), single-cell proteomes from CN4 and CN6-derived epithelial cells showed the strongest separation, whereas CN11 cells occupied an intermediate position (**Fig. 5d**). Moreover, protein abundance changes between CN6 and CN4 were strongly correlated between single-cell and neighborhood-level proteomes across the 1,045 commonly quantified proteins (Pearson’s *r* = 0.73; **Fig. 5e**). These results provide orthogonal evidence that neighborhood-associated proteomic differences identified at the multicellular level are detectable within individual carcinoma cells, supporting a contribution of spatial context to tumor-cell proteomic state.

**Fig. 5.**
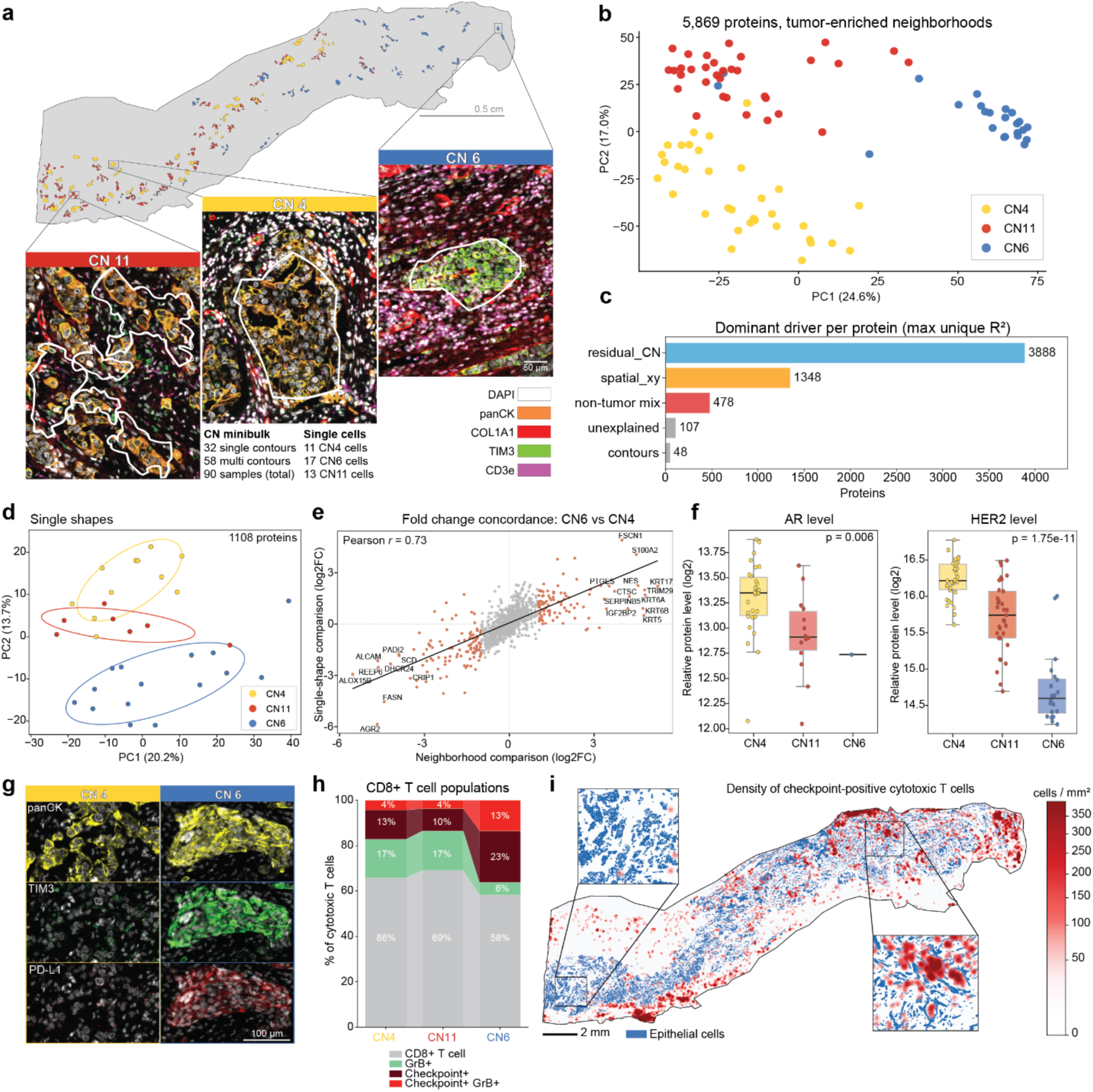
CycIF-guided deep visual proteomics reveals tumor niche-specific molecular programs. **(a)** Whole-section map of CN4, CN11 and CN6 samples with zoom insets of representative contours. CN11 and CN4 images show one sample illustrating a multi and single sample respectively, while CN6 shows one part of a sample. **(b)** Principal-component analysis of CN proteomes separating samples into three groups corresponding to their niche identity. **(c)** Number of protein groups assigned to neighborhood identity, spatial position, non-tumor cell composition or sampling strategy. Proteins that did not meet the criteria are shown as unexplained. (**d**) Principal-component analysis of 33 carcinoma single-cell proteomes. **(e)** Concordance of log₂ fold changes for CN6 versus CN4 between CN proteomics and single-cell proteomics shows strong correlation (Pearson’s *r* = 0.73). **(f)** Androgen receptor and HER2 abundances in CN proteomes as unimputed log2 intensities. Samples without a value were omitted. Groups were compared by Kruskal–Wallis tests (df = 2). **(g)** Representative immunofluorescence images of CN4 and CN6 samples highlighting the different marker intensity of TIM-3 and PD-L1. **(h)** Cytotoxic T cells (CD8-positive) in each neighborhood were grouped as granzyme B only, positive for PD-1, LAG-3, CTLA4 or TIM-3, both, or neither. The composition of cytotoxic T cells differs across neighborhoods (chi-square test, χ² = 87.8, df = 6, p = 8.8 × 10⁻¹⁷). Pairwise tests show that CN6 differs from CN4 and from CN11 (Holm-adjusted p = 2.2 × 10⁻⁴ and 8.5 × 10⁻¹⁷), whereas CN4 and CN11 do not differ (p = 0.88). **(i)** Density shows cytotoxic T cells positive for PD-1, LAG-3, CTLA4 or TIM-3, counted in 20 µm bins, Gaussian-smoothed with a sigma of two bins, and expressed as cells/mm². Carcinoma cells are shown in blue.

We next asked whether these spatially distinct tumor ecosystems harbored therapy-relevant proteomic programs (**Extended Data Fig. 5b**). Because AR and HER2 are frequently expressed in SDC and represent established therapeutic targets ^22,23^, we first examined their relative abundance across the three tumor neighborhoods. Consistent with histopathology-based diagnostic assessment (**Extended Data Fig. 5c)**, proteomics revealed pronounced spatial heterogeneity in AR and HER2 abundance across the tumor section. Both proteins were most abundant in the tumor core (CN4) and lowest in CN6. AR was identified in only one of the 23 CN6 samples, whereas HER2 was detected in most regions but at 3.1-fold lower abundance in CN6 compared to CN4 (**Fig. 5f**). These findings demonstrate pronounced spatial heterogeneity in established therapeutic targets that would be obscured by conventional bulk-tissue measurements.

Because CN6 showed the lowest abundance of both established targets, we next asked whether integrating imaging and deep proteomics could uncover alternative therapy-relevant features of this niche beyond AR and HER2. Multiplex imaging revealed elevated TIM-3 levels in CN6 epithelial cells, which we independently validated using a second antibody (**Fig. 5g** and **Extended Data Fig. 5d**). About half of all CN6 carcinoma cells (54.7%) also expressed PD-L1 (**Fig. 5g**). Although neither checkpoint protein was quantified by LC-MS, the proteomic data provided orthogonal evidence of an immune-activated, interferon-associated state in these niches. Interferon-response signatures were elevated in CN6 and CN11, and were most pronounced in single-cell carcinoma proteomes from CN6. (**Extended Data Fig. 5e, f**). Consistently, STAT1 and proteins involved in MHC class I antigen processing and presentation were more abundant in CN6 (**Extended Data Fig. 5e**). Variance partitioning assigned these proteins predominantly to neighborhood identity rather than non-tumor cell composition, further supporting a distinct interferon-associated proteomic state in this tumor niche.

We next investigated whether this tumor-cell phenotype was accompanied by a distinct local immune microenvironment. CN6 contained a higher proportion of cytotoxic T cells expressing inhibitory receptors, including PD-1, LAG3, CTLA4 and TIM-3, and these cells were more frequently found among the nearest neighbors of CN6 carcinoma cells (**Fig. 5h, i and Extended Data Fig. 5 g-i**). Together with the elevated interferon-response and antigen-presentation signatures, these findings define a spatially restricted tumor-immune niche characterized by TIM-3/PD-L1-positive epithelial cells and neighboring cytotoxic T cells expressing multiple inhibitory receptors. This organization is consistent with an immune-activated but potentially regulatory microenvironment, although its functional consequences require further investigation. Clinical studies have reported only low to modest response rates to PD-1– and CTLA-4-directed therapies in SDC^19,24^, highlighting the need to explore alternative immunotherapeutic strategies. Our identification of a spatially restricted TIM-3-associated tumor-immune niche provides a rationale for further investigating this axis in SDC. The detection of TIM-3-positive epithelial cells was particularly intriguing because tumor-cell-associated TIM-3 expression has, to our knowledge, not been described in SDC.

Together, these results demonstrate how multiplex imaging-guided deep proteomics can resolve spatially distinct tumor-cell states and associated immune-regulatory programs within an individual heterogeneous tumor specimen.

## Discussion

Here, we address a key bottleneck in deep visual proteomics (DVP): the limited phenotypic information available to define proteomic sampling targets. By adapting high-plex cyclic immunofluorescence to laser microdissection-compatible membrane slides, we establish a workflow that can resolve cellular identity, state and spatial context while retaining compatibility with ultra-low-input proteomics. The workflow uses commercially available immunofluorescence reagents and conventional fluorescence microscopy rather than a dedicated multiplex imaging platform, providing a cost-effective and platform-flexible approach for implementation across different experimental infrastructures.

An important consideration when combining cyclic immunofluorescence with ultrasensitive mass spectrometry is the potential trade-off between increased imaging information and proteomic sensitivity. We find that repeated staining, washing and bleaching reduced protein identifications modestly, mainly because of lower total MS signal rather than systematic distortion of the measured proteome. The workflow preserved cell-type-specific protein abundance patterns, cellular compartment representation and major biological differences, with highly concordant measurements on two mass spectrometry platforms. Thus, increased spatial and phenotypic information comes at a modest cost in proteome coverage. This trade-off may nevertheless favor many spatial proteomics applications because more precise phenotypic definition reduces biological mixing during sampling and makes the resulting proteomes more specific and interpretable. Our tonsil benchmark provides a direct example. Imaging-defined differences in B-cell proliferation were recapitulated by corresponding proteomic programs, whereas H&E-guided sampling provided less precise separation of these states. Multiplex imaging therefore acts as a biological ‘filter’ for exploratory proteomics, allowing sampling strategies to be based on cellular phenotype, state and spatial context rather than morphology alone. This becomes particularly relevant in heterogeneous tissues such as solid tumors, where molecularly distinct cell states can coexist within histologically similar regions.

The SDC experiment shows how this spatial information can improve proteomic sampling in a highly heterogeneous tumor. Spatial neighborhoods explained proteomic variation beyond measured cellular composition and absolute tissue position, while single-cell measurements showed that these neighborhood-associated differences were also detectable within individual carcinoma cells. Multiplex imaging can therefore guide both which cells to be sampled and the spatial context in which their proteomes are interpreted. The distinct AR/HER2-, stromal/EMT– and interferon-associated programs show how this approach can resolve molecularly distinct tumor ecosystems, although these findings remain exploratory in a single tumor. The spatially restricted TIM-3-associated phenotype also shows how multiplex imaging can nominate candidate therapeutic features for subsequent validation. Tumor-cell-associated TIM-3 expression has, to our knowledge, not previously been reported in SDC although it has been described in breast cancer ^25^. Its biological and therapeutic significance will require validation in independent tumors and functional studies.

Our workflow also scales to cohort-level spatial phenotyping. Across 177 tumor cores from 98 patients, we transferred the imaging workflow across independent laboratories, staining chemistries and microscopy platforms while retaining the established cellular-neighborhood definitions without retraining. Systematic proteome profiling of imaging-defined niches across large patient cohorts remains an important next step, but the workflow provides a practical route to use clinically defined spatial architectures to prioritize and stratify subsequent proteomic sampling.

Several limitations remain. First, we performed the neighborhood-resolved proteomic analysis in a single SDC specimen; the data therefore demonstrate intratumoral spatial heterogeneity rather than recurrent SDC subtypes. Despite extensive spatial and single-cell profiling, the identified molecular programs and potential therapeutic vulnerabilities remain exploratory and require validation across independent tumors. Second, increasing imaging plex and cycle number may further reduce MS sensitivity, so panel design must balance phenotypic resolution against proteome depth for each biological question. Third, although we demonstrate 28-marker imaging across seven cycles, the current workflow requires approximately one day per cycle when antibodies are incubated overnight. Shorter incubation times, additional fluorophores per cycle or alternative staining strategies could substantially increase throughput. Finally, the current workflow still relies on experimentally measured markers to define cellular phenotypes. Pathology foundation models, H&E-based cell-type prediction and virtual immunofluorescence^26–28^ could reduce the number of markers needed for cell identification and allow experimentally measured channels to focus on functional states, signaling activities and subcellular phenotypes rather than lineage assignment.

Together, these results establish that high-dimensional multiplex imaging can serve as an information-rich front end for DVP, enabling spatially informed proteomic sampling across heterogeneous tissues. This approach enables systematic analysis of how cellular state, spatial context and the microenvironment shape proteomic phenotypes across tissues and clinically annotated cohorts.

## Acknowledgments

This study was supported by grants from the Federal Ministry of Education and Research (BMBF) (161L0222 to J.N. and F.C., and 03LW0239K to S.S.) and the European Research Council (101115681, ERC starting grant to F.C.). We thank the MDC technology platform ‘Proteomics’; G. Dörpholz, P. Larsen, L. Röleke and J. Engel for administrative support; C. Backhaus and J. König for laboratory support. We thank Volker Bruns and Michaela Benz for their support with MIKAIA software and Damian Rieke for his great input on the salivary duct carcinoma data.

## Author Contributions

Conceptualization: S.F. and F.C.

Methodology: S.F., J.N., M.S. and F. C.

Resources: S.S. and F.K.

Experiments: S.F.

Data curation: S.F., J.N. and M.S.

Data analysis: S.F., M.S. and F.C.

Figures: S.F., M. S. and F.C.

Supervision: S.S., L.R. and F.C.

Funding acquisition: S.S., F. K. and F.C.

Writing of the original draft: S.F. and F.C.

All authors have reviewed and edited the manuscript.

## Competing interests

F.K. is a co-founder of Aignostics and lead medical advisor and board member of Aignostics. L.R. is a full-time employee at Aignostics and M.S. and S.S. are part-time employees.

## Methods

### Sample collection and tissue processing

#### Tonsil samples

Two human palatine tonsil specimens were included as reference tissue for antibody panel validation and as a benchmark for the proteomic comparison. Both were obtained from routine tonsillectomies performed for recurrent tonsillitis in a 33-year-old female patient and a 26-year-old male patient. Tonsil tissue was selected because its epithelial and lymphoid compartments provide a broad range of cell types and marker expression patterns, enabling robust assessment of staining specificity across the marker panel.

#### Salivary duct carcinoma sample

The tissue sample was obtained from an untreated left submandibular gland specimen of an 83-year-old female patient.

Histopathological evaluation classified the tumor as invasive ductal carcinoma, not otherwise specified (ICD-O 8500/3), of the submandibular gland (ICD-10 C08.0). The tumor measured 35 mm in diameter and showed extraparenchymal extension, extensive lymph node metastases, vascular and lymphatic invasion, and perineural invasion (Pn1); it was graded as high grade (G3). The tumor was resected with clear but close margins (R0; minimal distance to the resection surface <1 mm). The final classification was pT3 pN3b (37/50) L1 V1 Pn1 R0 according to the 8th edition of the AJCC TNM classification. Immunohistochemical and molecular characterization revealed no evidence of HPV association (p16-negative, with no HPV DNA detected). Immunohistochemical biomarker evaluation showed PD-L1 expression (clone E1L3N) with a tumor proportion score (TPS) of 0%, an immune cell (IC) score of 10%, and a combined positive score (CPS) of 10; androgen receptor positivity in 25% of tumor cells at strong intensity; and focal HER2 3+ expression. Following resection, the patient received adjuvant radiotherapy (63.9 Gy) completed two months after primary resection. Local recurrence was documented four months after primary resection, after which no further tumor-directed treatment was administered (best supportive care); the patient died half a year later.

#### Lung squamous carcinoma cohort

The patient cohort represents a subset of a previously described NSCLC cohort^16^, comprising exclusively lung squamous cell carcinoma (LUSC) cases with the strongest prognostic associations identified by the previously applied methodology. The original cohort was analyzed using multiplex imaging and comprehensive AI-based cellular neighborhood analysis, which identified tissue niches associated with patient survival and enabled improved risk stratification. Tissue sections from the same tissue microarray (TMA) blocks of this LUSC subset were used for cyclic immunofluorescence using a similar marker panel.

#### Tissue processing and histopathological evaluation

Tissue specimens for all experiments were fixed in 10% buffered formalin and processed into a formalin-fixed, paraffin-embedded (FFPE) tissue block. Histopathological evaluation, including tumor diagnosis, grading, pTNM classification, assessment of vascular and lymphatic invasion, and tumor staging, was conducted in accordance with the 8th edition of the AJCC TNM classification. After diagnostic evaluation, the FFPE blocks were archived at room temperature in the Institute of Pathology at the Charité University Hospital, Campus Mitte. All procedures were carried out in compliance with the ethical principles outlined in the Declaration of Helsinki and were approved by the Ethics Committee of the University Charité University Medical Department in Berlin (EA4/243/21).

### Preparation of PPS membrane slides

For comparisons in **Extended Data Fig. 1c**, PPS membrane slides were either incubated under white light for 2 h or under UV light for 2 h, both at a distance of 20 cm to avoid temperature effects while quenching the membrane’s autofluorescence. Mean autofluorescence was measured with the Zeiss Axioscan 7 pre– and post-incubation. Control slides were stored in the dark. For all following experiments, slides were incubated under white light.

Prior to tissue mounting, the slides were coated with Poly-L-Lysine (PLL). To clean the slides, they were washed in 70% EtOH for 5 minutes and then rinsed three times with double-distilled (ddH2O) water. The slides were dried completely while protected from dust before incubation with 1× PLL (0.1mg/mL) for a minimum of 15 minutes. PLL was diluted freshly from a 10x frozen stock. PLL was applied to the entire surface of the continuous side of the membrane. The PLL was drained from the slides before they were dried at room temperature overnight.

For comparisons of membrane coating (**Extended Data Fig. 1d**), chrome alum gelatin and Vectabond® (APES) were tested. For Vectabond® treatment, the slides were washed in acetone for 5 minutes. Meanwhile, 500 µL of Vectabond® was mixed with 25 mL of acetone. After washing, excess acetone was drained, and the slides were immediately transferred to the prepared coating solution for 5 minutes. The slides were then drained, rinsed three times with ddH2O, and dried at room temperature overnight. For chrome alum gelatin coating, 1 g of gelatin was gradually dissolved in 200 mL of 50°C ddH2O. After cooling to room temperature, 0.1 g of chrome potassium sulfate was added and stirred until completely dissolved. The slides were cleaned in EtOH for 5 minutes and then rinsed three times with ddH2O. The coating solution was filtered and poured into a preheated (60°C) dish. Slides were dipped five times in the coating solution for 5 seconds each and then drained on filter paper. The slides were then dried at 37°C overnight.

### Tissue Sectioning

FFPE tissue blocks were sectioned into 3 µm thick slices (except tonsil sections in proteomic comparison in Fig. 2 at 5 µm) using a microtome and collected in a 50 °C water bath for optimal section unfolding. The sections were mounted onto the continuous side of the PPS frame slides and dried at 37 °C overnight.

### Cyclic Immunofluorescence

Mounted tissue sections were baked at 60°C for 1 hour to ensure optimal adherence to the membrane slides. The slides were then deparaffinized in Neo-Clear (Sigma-Aldrich, 1.09483.5000) twice for 5 minutes each, followed by rehydration in 99% ethanol (2×), 80% ethanol, 70% ethanol, and 1× PBS (3×) for 1 minute each.

Antigen retrieval (AR) was performed in a steamer using 1× EnVision FLEX Target Retrieval Solution High pH (diluted to 1× in ddH₂O; Agilent Dako, cat. no. K8004) for 40 minutes. Due to reduced deparaffinization time to minimize membrane deterioration, the AR incubation time was extended. Slides were cooled to room temperature in AR buffer for a minimum of 30 minutes before subsequent washing steps. All washing steps were performed in 1× PBS three times for 5 minutes each.

For tissue quenching, slides were incubated in 4.5% H₂O₂ (Sigma-Aldrich, #31642-M) and 24 mM NaOH (Sigma-Aldrich, #72068) diluted in 1× PBS under white light for 60 minutes, followed by washing. Tissue sections were then outlined using a PAP pen (Science Services, #N71312-N). A 1 mg/mL LiBH₄ solution (STREM Chemicals, #93-0397) was freshly prepared in ddH₂O and applied to the outlined tissue sections after 10 minutes of activation. Samples were incubated for an additional 10 minutes, followed by washing. Subsequently, a 1:3 dilution of the working TrueView solution (Vector Laboratories, #SP-8400-15) in ddH₂O was applied to the tissues for 30 seconds, followed by washing. Hoechst staining (Thermo Fisher Scientific, #62249; 1:1000 dilution in 1× PBS) was performed for 5 minutes at room temperature, followed by washing.

Prior to mounting, lab tape (Ext. Fig. 1e) was attached to coverslips (Marienfeld, #0101222), and tissues were mounted using 50% glycerol in 1× PBS and imaged for background subtraction. Following image acquisition, tissues were vertically immersed in 1× PBS, and coverslips were detached within seconds. Samples were subsequently washed further.

Tissues were then incubated in blocking buffer (3% BSA in 1× PBS supplemented with FcR-Block at 1:50 dilution; BD Biosciences, #564219) in a humidified chamber for 30 minutes at room temperature. Antibodies diluted in blocking buffer were incubated overnight at 4°C, followed by washing. Only during the first staining cycle, secondary antibodies diluted in blocking buffer were incubated for 1 hour at room temperature, followed by washing. Tissues were then mounted and imaged as described above.

After coverslip removal and washing, fluorophores were bleached by LiBH₄ incubation followed by TrueView treatment, as described above. Subsequent antibody incubation rounds and all downstream steps were performed cyclically.

At the end of the cyclic staining protocol, tissue sections were counterstained with H&E, starting from the hematoxylin incubation step.

Commercially available blocking solutions were tested, however negatively affected tissue integrity over time.

### H&E staining

Mounted tissue sections were baked at 60°C for 1 hour, deparaffinized, and rehydrated as described above, with final washes in double-distilled water (2×) for 1 minute each. For staining, the slides were incubated in Mayer’s hematoxylin for 3 minutes, followed by incubation in tap water for 10 minutes and a brief rinse in double-distilled water twice. Subsequently, the slides were incubated in eosin for 30 seconds, rinsed twice in double-distilled water, and dehydrated by dipping 10 times each in 70% ethanol, 80% ethanol, and 99% ethanol (2×).

### Antibodies

All details can be found in **Supplementary Table 9.**

### Imaging

Images were acquired using the Zeiss Axioscan 7 slide scanner equipped with a Colibri 5/7 light source and filter set 91 HE LED. LEDs at 385nm, 475nm, 555nm, 630nm and 735nm were used at 5%, 25%, 50%, 75% and 100% intensity for Hoechst, AF488, AF555, AF647 and AF750 respectively. Each cycle was imaged using an EC Plan-Neofluar 20x/0.50 M27 objective at 2×2 binning. Exposure times were adjusted for each antibody ranging from 3-200ms.

### Image pre-processing

Raw images were processed with MCMICRO^29^, a Nextflow-based pipeline^30^. We used a fork of the pipeline (github.com/josenimo/mcmicro/35ad340) that runs a custom ASHLAR build. Jobs ran on the BIH high-performance computing cluster. For illumination correction, we estimated the flat-field and dark-field profiles for each cycle from all tiles with BaSiC^31^. These profiles were then applied to every tile during stitching. For stitching and registration, we used ASHLAR^32^ to stitch and register cycles to each other. Within each cycle, ASHLAR aligns neighbouring tiles by phase correlation of their overlapping regions. It then registers each later cycle to the reference cycle. The build we used (josenimo/jose_ashlar v1.20.0 for the tonsil and SDC images; v1.21.0 for the lung cancer TMA images) first estimates and corrects a global rotation of each cycle against the reference, which is needed because the slide is re-mounted between cycles. It then refines the alignment tile by tile. For autofluorescence (background) subtraction, we used the Backsub module (Schapiro lab; v0.4.1 for tonsil and SDC images, v0.5.1 for lung cancer TMA images). For each antibody channel, the matching channel from the blank first cycle (same fluorophore and filter) was scaled by the ratio of the two exposure times and subtracted pixel by pixel. Negative values were set to zero.

For the lung cancer cohort images, MCMICRO was run in TMA mode. After background subtraction, the individual cores were found and cropped with Coreograph (labsyspharm/unetcoreograph v2.4.6; ‘--downsampleFactor 6 –-buffer 2’), using the DAPI channel of the blank cycle. Stitching errors that appeared in the first cycle were removed by using the last cycle as the registration reference instead. The maximum tile shift was set per slide (50–100 µm), and for one slide a cropped sub-region of the scan was processed.

### Image analysis and contour export for laser microdissection

#### Tonsil samples for image quality comparisons

Tissue sections from one patient donor were used for this comparison. For cell segmentation and cell type identification, the FL Cell Analysis application in MIKAIA® 2.4.3dev2 was used. Two rectangular regions (0.141 mm² and 0.145 mm²) corresponding to identical locations in neighboring tissue sections were selected for analysis. Cell segmentation was performed in MIKAIA® using the “membrane+nuclear XXL AI” mode, which is based on a custom-trained Cellpose-SAM model. CDH1, Na/K-ATPase, CD20, CD31, COL1A1, αSMA, and CD3ε were used to define the outer cell boundaries. The cell area was restricted to 5–900 µm², and the segmentation sensitivity was set to 4. The signature matrix used for cell phenotyping is provided in the **Supplementary Table 10**. Marker-specific thresholds were adjusted individually.

#### Tonsil samples for proteomic comparison

Tissue sections from one patient donor were used for this analysis. 50,000 µm^2^ annotations for T cell, B cell and epithelium enriched regions were created in QuPath v0.6.0 based on marker positivity for CD3ε, CD20 and E-Cadherin in the cyclic immunofluorescence staining. Annotations in the H&E-only section were chosen at similar locations, focusing on areas inside and outside germinal centers for B-cell and T-cell regions, respectively, as well as in the epithelium (**Fig. 2b**). Samples were dissected following annotation transfer via QuPath-to-LMD^33^.

#### Salivary duct carcinoma sample

Due to the large dataset, the analysis was restricted to the tumor region, which was annotated by an experienced pathologist based on the H&E staining. Cell segmentation and phenotyping were performed using the FL Cell Analysis application in MIKAIA® v2.4.3dev2. The “membrane+nuclear XXL AI” mode was again used for segmentation. Na/K-ATPase, CD20, CD31, CD56, CD163, and CD3ε were selected to define the outer cell boundaries. The cell area was set to 0–9,999 µm², and the segmentation sensitivity was set to 6. The signature matrix used for cell phenotyping is provided in the **Supplementary Table 2.** Marker-specific thresholds were adjusted individually. CD45 and vimentin were excluded from the analysis due to staining artifacts. For cellular neighborhood analysis, the Cellular Neighborhood (CN) application was used with 30 nearest neighbors and 16 clusters for k-nearest neighbor (k-NN) classification. Cell type and CN labels were exported from MIKAIA® as .geojson files and imported to QuPath v0.6.0. Cellular neighborhood (CN) sample annotations (∼250 cell contours) were then generated. For single-cell samples, cell type contours were selected directly. Both types of annotations were subsequently transferred to the laser microdissection system using QuPath-to-LMD^33^.

#### Lung squamous cell carcinoma cohort

##### Cohort

Of the 180 newly imaged LUSC tissue cores from 100 patients, 177 cores from 98 patients were linked to the original cohort using the case-to-core mapping of Schallenberg et al.^16^. The 359 tissue cores of the same patients from the original study served as reference cores. UICC8 stage and overall survival were taken from the clinical data of the original cohort.

##### Cell detection and marker classification

Nuclei were segmented on the DAPI channel at native resolution (0.346 µm/px) using StarDist^34^, after normalizing each 2,500 px image tile to the 1st and 99.8th intensity percentiles of the whole image. For each detected cell and marker, a 256 × 256 px crop centered on the nucleus was extracted, resampled to the classifiers’ training resolution (0.445 µm/px, 114 µm field of view), mirror-padded at image borders and clipped to its 1st–99th intensity percentiles. Marker positivity was predicted by twelve binary ConvNeXt^35^ classifiers of the original study, using an ensemble of five models per marker trained with different random seeds and averaging their sigmoid outputs. As in the original study, a cell was considered positive for a marker at a probability above 0.8, and cellular phenotypes were derived from marker combinations according to the original phenotype definitions.

##### Cellular neighborhoods

For each cell, the number of positive cells per marker within a 34 µm radius (including the cell itself) was counted, log-transformed (log1p) and normalized to sum to one. Each cell was assigned to the nearest of the ten LUSC neighborhood prototypes (cell niches) of the original study by Euclidean distance, and niche counts per core were obtained over all detected cells.

##### Risk scores

Risk scores were computed with the LUSC survival model of the original study (Yeo-Johnson transformation, maximum relevance minimum redundancy feature selection and Cox regression on niche counts and UICC8 stage), applied without modification; the model reproduced the stored test-set predictions of the original study exactly. Reference cores were scored with their original niche counts. Because the original survival model was developed using the reference imaging workflow, we used quantile mapping only to harmonize differences in the marginal distributions of neighborhood abundances between imaging workflows. For each neighborhood, the counts of the new cores were mapped from their mid-rank percentile to the corresponding quantile of the reference cores. The model coefficients, neighborhood definitions and risk-group thresholds were otherwise unchanged. The mapping was estimated out of fold in a five-fold cross-validation over patients to prevent information leakage.

##### Risk groups and survival analysis

Core-level risk groups (RS1–RS3) were defined by the tertiles of the 359 reference core scores. Patient-level scores were calculated as the mean of the core scores of a patient, separately for reference cores and for reference and new cores combined, and assigned to risk groups using the tertiles of the reference patient scores. Overall survival was analyzed with Kaplan–Meier estimates and the log-rank test across all 98 patients; median survival is reported per risk group, and curves are shown up to five years.

##### Risk score agreement

Agreement between new and reference cores was assessed on patient-level scores by the partial Spearman correlation, adjusting for UICC8 stage as a categorical covariate, since both scores share the stage term of the model.

Agreement of markers, phenotypes and neighborhoods. For each core, the fraction of cells positive for each of the twelve markers, the fraction of cells in each of the six cell lineages of the original phenotype definitions, and the fraction of cells in each of the ten cellular neighborhoods were calculated. Fractions were averaged over the cores of each patient, and agreement between new and reference cores was assessed per feature by the Spearman correlation across the 98 patients. Confidence intervals (95%) were obtained from 1,000 bootstrap resamples of patients, and two-sided p-values from 1,000 random permutations of the patient pairing between new and reference cores. P-values were corrected for the 28 features using the Benjamini–Hochberg procedure.

##### Matched core pairs

For visual comparison, new cores were matched by eye to a reference core of the same patient in a side-by-side viewer displaying both cores at the same physical scale. Three pairs, one per risk group, are shown in the main figure, and all other matched pairs in the Supplementary Information. For display, both cores were resampled to a common 2.5 µm/px grid, channels were contrast-stretched by percentiles, and niches of the reference cores were reassigned across the whole core.

##### Software

Analyses were performed in Python using NumPy, pandas, SciPy, scikit-learn, scikit-survival, pingouin, PyTorch, Matplotlib and StarDist.

#### Laser microdissection

Laser microdissection was performed using the Leica LMD7 system (software version 8.3.0.08259). All samples were collected with a 20× objective (HC PL FL L 20×/0.40 CORR), except for single-cell contours, which were collected using a 63× objective (HC PL FLUOTAR L 63×/0.70 CORR PH2). Laser settings were optimized for each sample type. Contours were dissected in “middle-pulse” mode using a head current of 50–60%. Samples were collected into low-binding 384-well plates.

### Proteomic sample preparation and purification

Cell lysis was performed at 95°C for 60 min in lysis buffer (0.1% DDM, 5 mM TCEP, 20 mM CAA, 100 mM TEAB; 2 µL per well) using a Bio-Rad thermal cycler. After cooling to room temperature, 4 ng of LysC (Promega, #VA1170) in 1 µL per well were added, and samples were incubated at 37°C for 4 hours for enzymatic digestion. Subsequently, 6 ng of trypsin (Promega, #V5117) in 1 µL per well were added, followed by overnight incubation at 37°C. Samples were then vacuum-dried at 60°C for 45 minutes and stored at −20°C until purification.

Immediately prior to LC–MS analysis, peptides were purified using EvoTips (Evosep, EvoTip Pure, #EV2013) according to the manufacturer’s instructions. Peptides on EvoTips were stored in buffer A and measured immediately.

### Liquid chromatography and mass spectrometry (LC-MS)

Peptides were eluted directly from EvoTips using the Evosep One system onto an Aurora Elite column (IonOptics) coupled to a trapped ion mobility spectrometry quadrupole time-of-flight mass spectrometer (timsTOF Ultra2, Bruker Daltonics). Peptide separation was performed using the Evosep Whisper Zoom 40 samples-per-day (40 SPD) gradient, and data was acquired in standard dia-PASEF mode covering a m/z range of 400-1000, a mobility range of 0.64 –1.37 1/K0 and 100ms ramp time.

For machine comparison in **Ext. Fig. 2c&e**, peptides were eluted directly from EvoTips using the Evosep ENO system onto a 15 cm in-house packed C18 analytical column (75 μm inner diameter, packed with 1.9 μm ReproSil-Pur C18-AQ silica beads; Dr. Maisch, Germany) coupled to an Orbitrap Astral instrument. Peptide separation was performed using the Evosep Whisper Zoom 40 SPD gradient. Acquisition was performed in DIA mode (resolution = 240000, 3 ms, 380-1100 m/z, norm. AGC target = 500 %).

### Proteomic data analysis

Proteomic raw data were analyzed using DIA-NN v2.0 (Academia)^36^ with a predicted human spectral library supplemented with predicted mouse and rabbit IgG peptides (UniProt, 2025). The default settings were used with the following modifications: a maximum of two missed cleavages, one variable modification per peptide, Ox(M) and Ac(N-term) as variable modifications, a precursor mass range of 400–1,000 m/z, a peptide length range of 7–30 amino acids, a precursor charge range of 2–4, MS1 and MS2 mass accuracies of 15 ppm, and match-between-runs (MBR) enabled.

#### Tonsil samples

Downstream data analysis was performed in R v4.5.2. For hierarchical clustering, differential abundance analysis, precursor abundance distribution, and comparison of mean protein intensities, proteins were required to be detected in at least 70% of samples within each method and cell type. Differential abundance was assessed using Welch’s two-sided *t*-test followed by Benjamini-Hochberg false discovery rate (FDR) correction. Data visualization was performed using the **ggplot2** (v4.0.3) and **pheatmap** (v1.0.13) packages. Functional enrichment analysis was conducted using **enrichR** (v3.4).

#### Salivary duct carcinoma sample

For CN-samples, proteins were filtered in Perseus v1.6.15 to retain those detected in at least 70% of samples in any one cellular neighborhood (CN). Intensities were log2-transformed and median-centered within each sample. Missing values were then imputed separately for each sample from a normal distribution centered 1.8 standard deviations below the mean of the values observed in that sample, with a standard deviation of 0.3 times that observed standard deviation. Differential abundance between neighborhoods was tested with limma on this imputed matrix (neighborhood means model, empirical Bayes moderation with trend and robust estimation, Benjamini–Hochberg adjustment).

Single-cell proteomes from CN4, CN11 and CN6 were retained when at least 700 protein groups had intensity above zero, a threshold above the highest protein count in the empty wells (671). Filtered single cell raw files were re-analyzed in DIA-NN v2.0 (Academia)^36^ using a refined library from the CN proteome analysis. Protein groups quantified in at least 50% of retained cells in any one of the three neighborhoods were kept (1,108 protein groups; 41 cells). Intensities were log2-transformed and median-centered within each cell. Missing values were imputed per cell from a normal distribution down-shifted by 1.8 standard deviations, with a width of 0.3 standard deviations. Principal component analysis was performed on the imputed matrix 33 epithelial-classed cells after centering and scaling protein groups across cells. Hallmark GSVA scores, including the interferon-γ response, were calculated from the imputed matrix with a Gaussian kernel. Scores were compared across CN4, CN11 and CN6 with a Kruskal–Wallis test. That comparison excluded seven cells that imaging classified as non-epithelial.

For the concordance plot, Log2 fold changes for CN6 versus CN4 were taken from limma fits of the imputed single-cell and minibulk matrices (neighborhood means model, empirical Bayes moderation with trend and robust estimation). Genes detected in both analyses were matched by gene symbol (1,045 genes), retaining the protein group with the smallest P value when symbols were duplicated. Concordance was the Pearson correlation of these log2 fold changes (r = 0.73).

## Data availability

The mass spectrometry proteomics data have been deposited to the ProteomeXchange Consortium (http://proteomecentral.proteomexchange.org) via the PRIDE partner^37^ with the dataset identifier PXD088868 and are publicly available as of the date of publication. Image data have been deposited to the BioImage Archive repository with the accession no. S-BIAD4470 and are publicly available as of the date of publication. The integrated salivary duct carcinoma dataset is available for interactive exploration through a web dashboard hosted at the Max Delbrück Center (https://media.mdc-berlin.de/dvp-viewer/SDC/) and will be made publicly available as of the date of publication. Each dataset is stored as a SpatialData (0.9.0) Zarr (v3) store and opens directly in the browser in a Vitessce (4.2.2) viewer, allowing users to browse images, segmentation masks, and associated annotations without downloading data or installing software.

## Declaration of generative AI and AI-assisted technologies in the writing process

During the preparation of this manuscript, the authors used ChatGPT-5.6 and Cursor AI to improve the grammar, language, and readability of the text. All AI-assisted suggestions were carefully reviewed and, where appropriate, edited by the authors, who take full responsibility for the final content of the manuscript.

## Extended Data Figures

**Extended Data Fig. 1.**
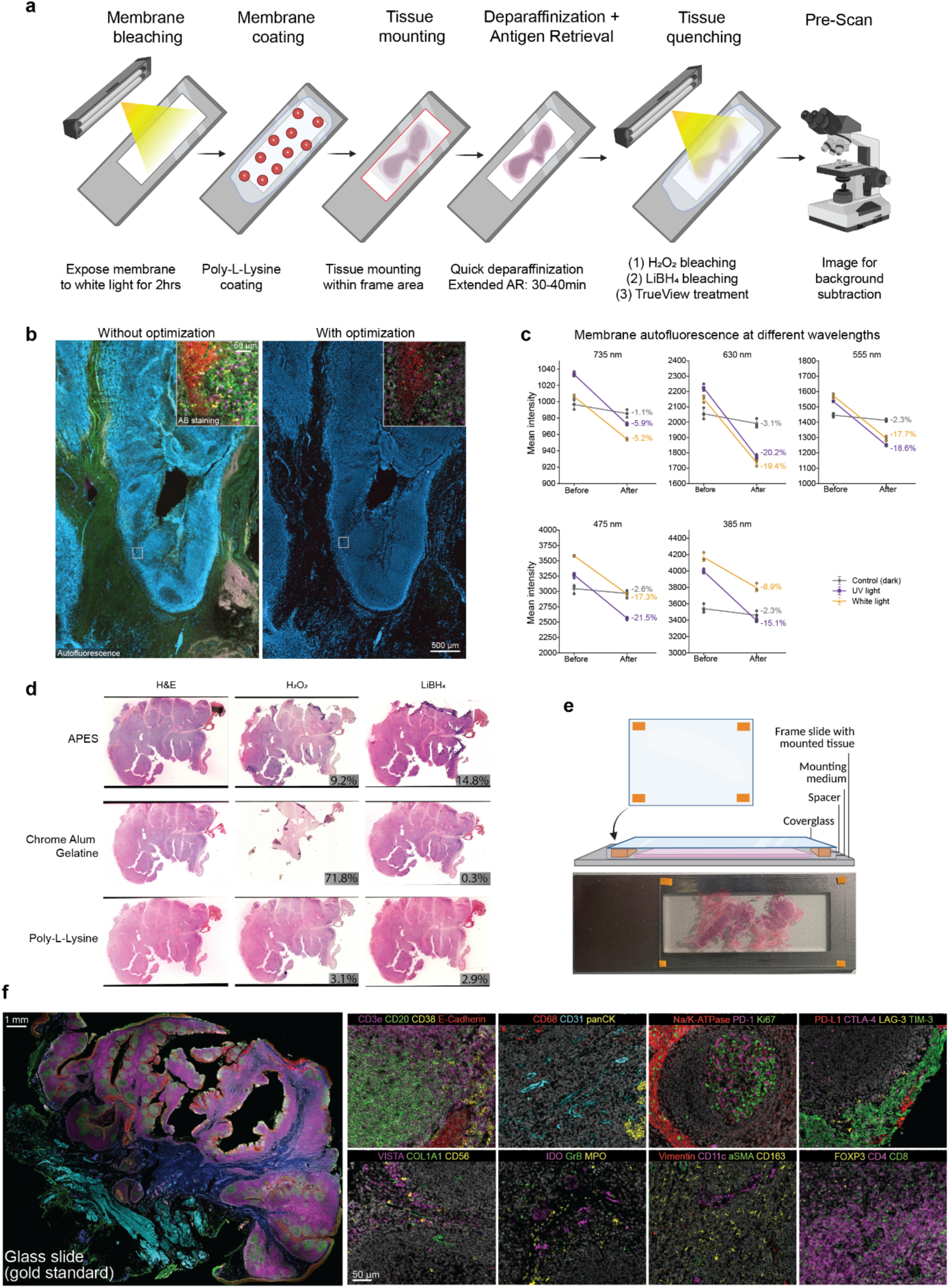
Optimization of cyclic immunofluorescence on membrane slides for high-quality spatial phenotyping. **(a)** Schematic overview of the membrane-slide workflow highlighting optimized slide and tissue preparation to reduce membrane and tissue autofluorescence while improving tissue adhesion. **(b)** Two 3-µm serial sections of formalin-fixed, paraffin-embedded (FFPE) human tonsil, prepared without (left) or with (right) the optimized protocol. Large images show tissue autofluorescence before staining, while insets show the corresponding boxed regions after staining for CD4 (green), FOXP3 (orange), CD8α (magenta), and E-cadherin (red). All images were acquired using identical LED intensities and exposure times and are displayed without background subtraction and with identical histogram adjustments. **(c)** Mean autofluorescence of polyphenylene sulfide (PPS) membrane slides at 735, 630, 555, 475 and 385 nm were measured before and after exposure to UV light or white light. Control slides were stored in the dark. Baseline autofluorescence varied across slides. Error bars indicate s.d. across samples. **(d)** Different combinations of slide coatings and fluorophore bleaching reagents were tested, identifying poly-L-lysine coating as the most effective. **(e)** Standard laboratory tape was attached to the coverslip before imaging and used as a spacer, reducing contact and friction between the coverslip and the tissue. **(f)** An adjacent 3-µm serial section of the same FFPE tonsil, corresponding to Fig. 1b, imaged on a standard glass slide, demonstrating comparable image quality.

**Extended Data Fig. 2.**
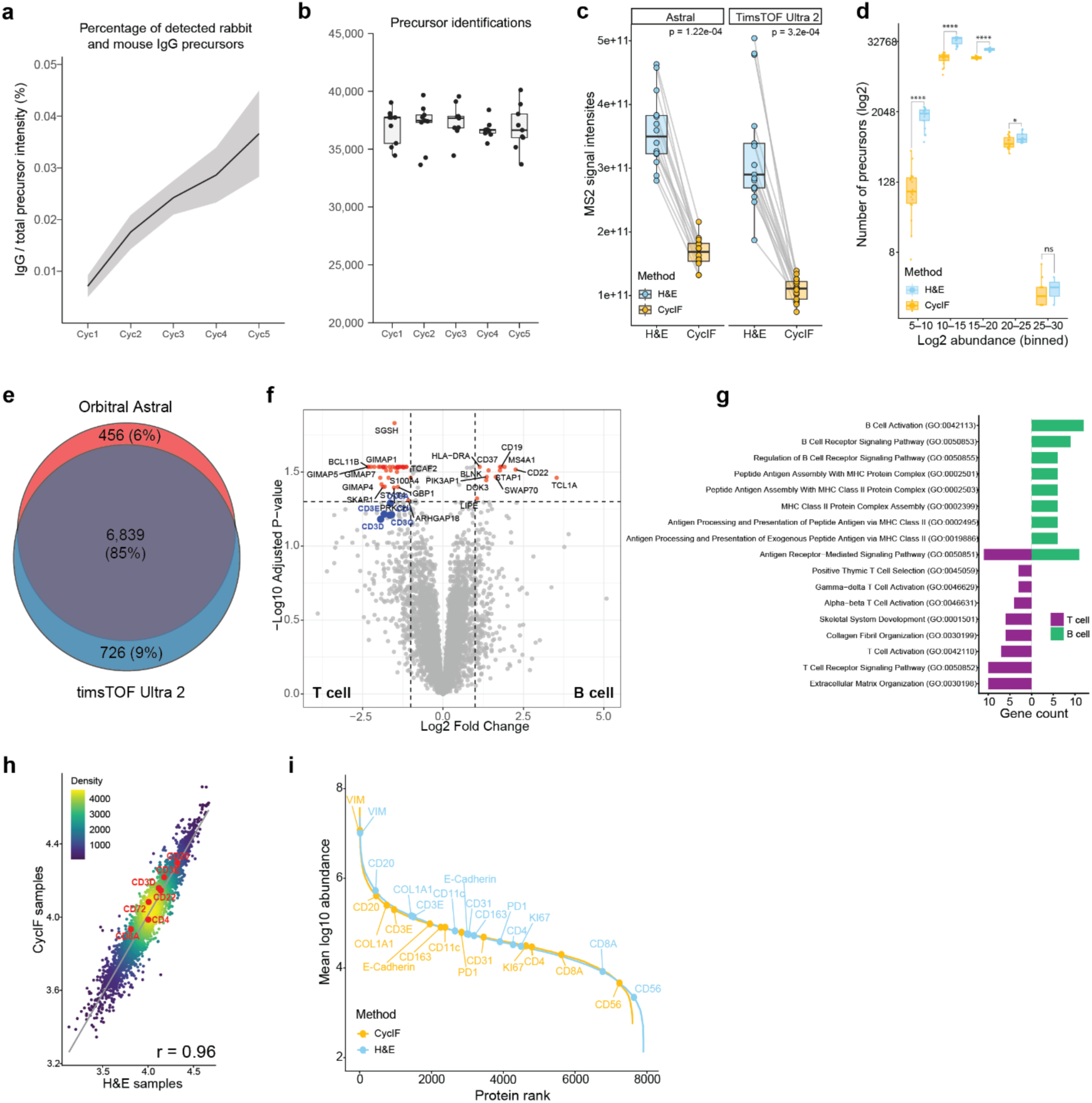
Assessing MS signal intensity, proteome coverage, and antibody carryover after cyclic immunofluorescence. **(a)** Mouse and rabbit IgG precursor intensity as a percentage of total precursor intensity across five CycIF cycles. The contribution increased by less than 0.01 % per cycle. n = 9 samples per cycle, similar samples were collected from serial sections stained for 1-5 cycles respectively. **(b)** Total precursor identifications remained stable across 5 cycles. n = 9 samples per cycle, similar samples were collected from serial sections stained for 1-5 cycles respectively. **(c)** Median MS signal intensities were 2.1–2.6-fold higher in H&E-stained samples compared to cyclic immunofluorescence-stained samples measured on the timsTOF Ultra 2 and Orbitrap Astral instruments. Significance was calculated using paired two-sided Wilcoxon signed-rank tests: Orbitrap Astral, P = 1.22 × 10⁻⁴; timsTOF Ultra 2, P = 3.2 × 10⁻⁴. Orbitrap Astral, V = 105, n = 14 pairs; timsTOF Ultra 2, V = 153, n = 17 pairs. **(d)** Binned precursor abundances (log2) were compared between staining methods, showing stronger differences for low-abundance precursors. Significance was calculated using a Mann–Whitney U test. **(e)** Venn diagram showing substantial overlap of identified proteins from similar samples measured on the Orbitrap Astral compared to the timsTOF Ultra 2. **(f)** Volcano plots showing differential protein abundance between T cell–enriched and B cell–enriched samples stained by H&E. Differential abundance was assessed using Welch’s *t*-test for 6 samples per group. Red dots indicate proteins with a log2 fold change < −1 or > 1 and FDR (BH) < 0.05. **(g)** Enrichment analysis was performed using the significantly differentially abundant proteins highlighted in red (Fig. 2f). **(h)** Pearson correlation of mean protein intensities across all H&E– and cyclic immunofluorescence-stained samples. Pearson r = 0.956, 95% CI 0.954–0.958, n = 7,370 proteins, df = 7,368, P < 2.2 × 10⁻¹⁶. **(i)** Dynamic range of protein abundances highlighting the identified marker proteins from the cyclic immunofluorescence panel. All keratins stained by panCK (clone: AE1/AE3) were detected but not highlighted in the plot.

**Extended Data Fig. 3.**
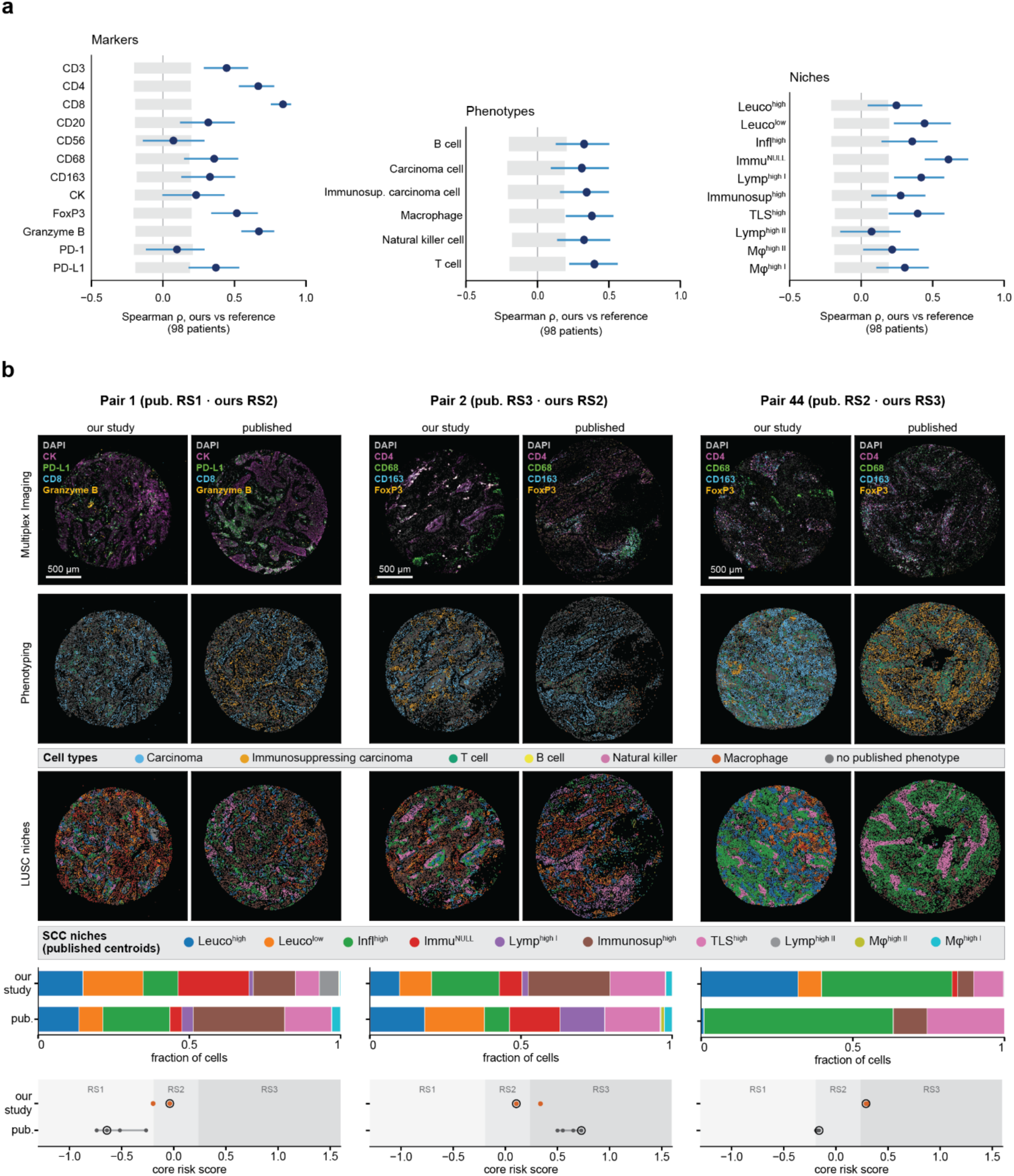
Cohort-wide imaging of lung squamous cell carcinoma cohort on membrane slides. **(a)** Correlation of marker expression (left panel), cellular phenotype abundance (middle panel) and neighborhood composition (right panel) between the two datasets. **(b)** Matched pairs between published cohort and our study with differing risk score definition.

**Extended Data Fig. 4.**
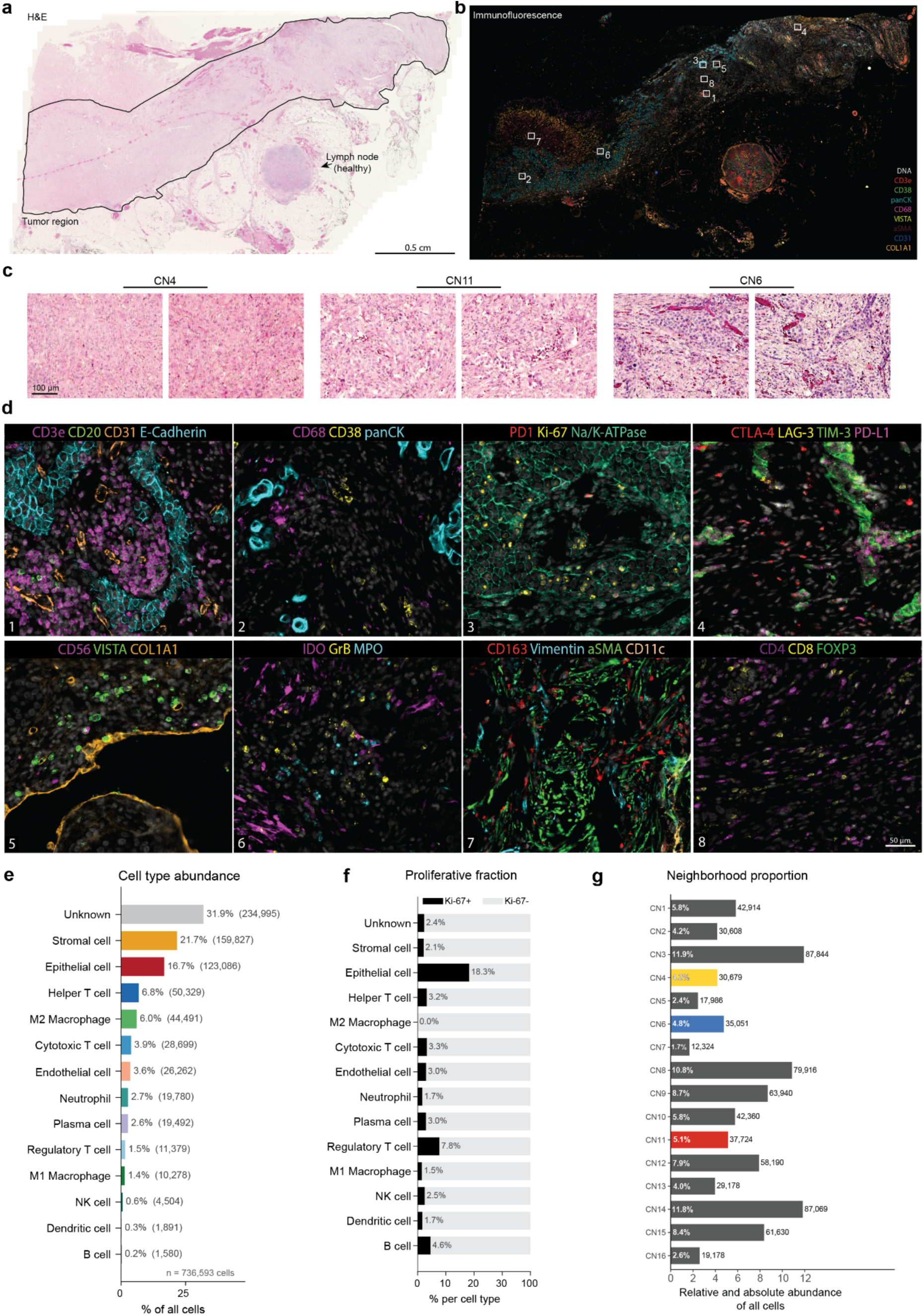
Spatial phenotyping of salivary duct carcinoma tissue section. **(a)** Hematoxylin and eosin (H&E) staining of a 3 µm FFPE salivary duct carcinoma section. The tumor region is outlined and a healthy lymph node is indicated by an arrow. **(b)** Multiplex immunofluorescence overview of the same SDC tissue section. **(c)** Zoomed-in regions of CN4, CN6 and CN11. **(d)** Magnified views of the regions marked in panel b, highlighting all markers from the stained panel. DAPI is shown in white. **(e)** Relative and absolute abundance of annotated cell types in the tumor region. Total number of cells = 736,593. **(f)** Proportion of Ki67-positive and Ki67-negative cells within each cell type group showing the proliferative fraction. **(g)** Relative (on bar) and absolute (right) abundance of cells assigned to the identified cellular neighborhoods.

**Extended Data Fig. 5.**
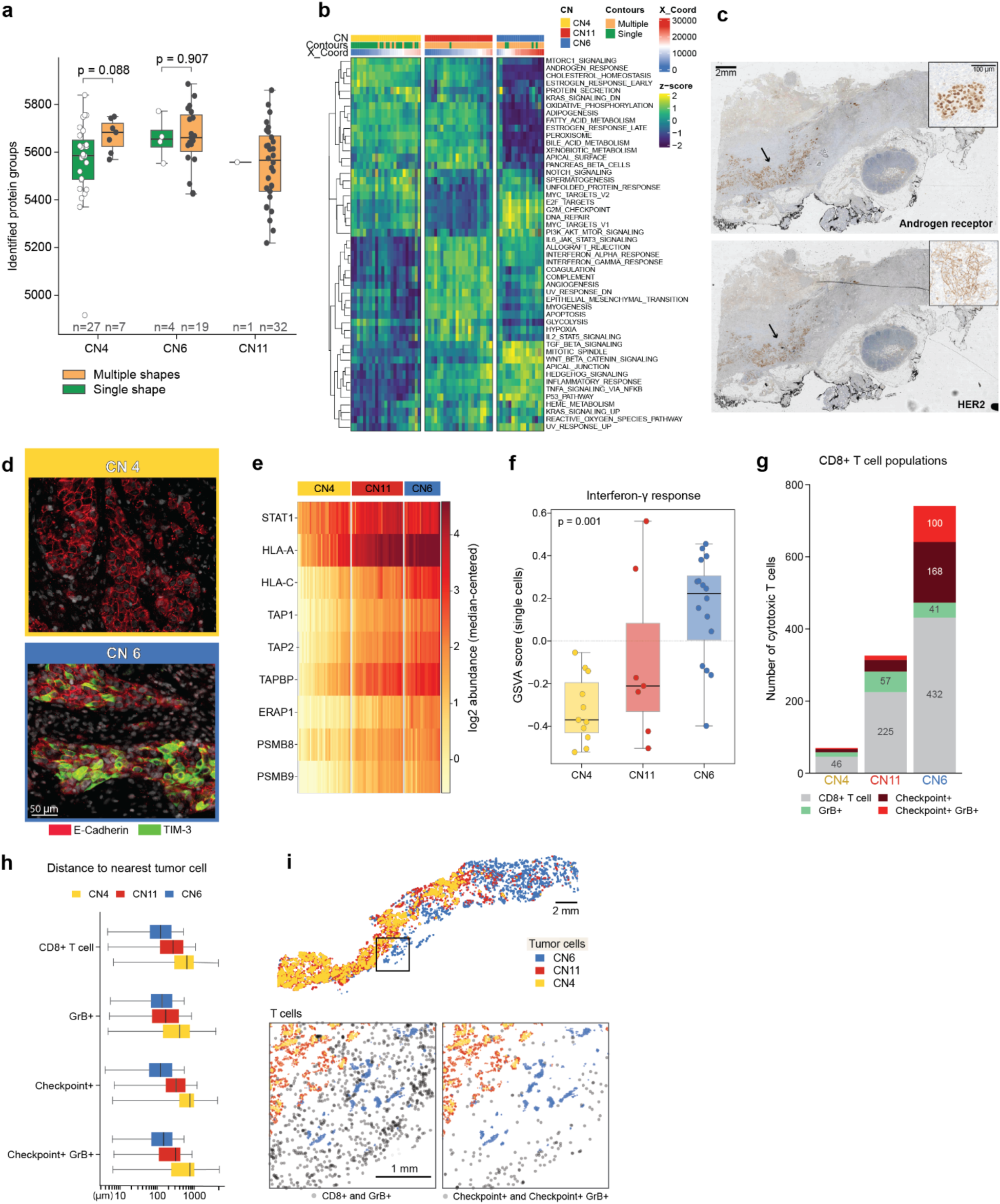
Single-cell and CN proteomics of cancer neighborhoods in the salivary duct carcinoma section. **(a)** Protein groups identified from single-contour and multiple-contour samples of CN4, CN6 and CN11 show no significant difference. Tested by two-sided Mann–Whitney U tests: CN4, U = 54, n = 27 versus 7, P = 0.088; CN6, U = 36, n = 4 versus 19, P = 0.907. CN11 was not tested (n = 1 single-contour sample). Whiskers extend to the most extreme value within 1.5 times the interquartile range. **(b)** Single-sample gene set enrichment scores for MSigDB Hallmark gene sets. **(c)** Clinical immunohistochemistry for the androgen receptor and HER2, performed by the Charité Department of Pathology for clinical tumor assessment. Arrows mark positive regions. Zoomed-in examples in the top right corner per image illustrate nuclear AR and membranous HER2 staining respectively. **(d)** E-cadherin and TIM-3 immunofluorescence in CN4 and CN6 on a serial section, using an independent TIM-3 antibody. Dapi is shown in white. **(e)** Median-centred log2 abundance of STAT1 and proteins involved in MHC I peptide loading and the immunoproteasome. Each column is one CN sample, ordered within each neighborhood. **(f)** Single-cell gene set variation analysis (GSVA) scores for the MSigDB Hallmark interferon-γ response gene set based on 22/200 quantified proteins. Whiskers extend to the farthest value within 1.5 times the interquartile range. **(g)** Number of cytotoxic T cells located in CN4, CN11 and CN6, stacked by population. The four CD8 populations differed across CN4, CN11 and CN6 (χ² = 87.8, df = 6, n = 1,137, Cramér’s V = 0.196, P = 8.8 × 10⁻¹⁷). **(h)** Distance from each cytotoxic T cell in the section to the nearest CN4, CN11 or CN6 tumor cell (n = 21,937 CD8+ T cells, 2,069 GrB+, 4,040 checkpoint-positive and 653 checkpoint-positive GrB+ cells). Boxes show the median and interquartile range; whiskers extend to 1.5 times the interquartile range. The axis is log10-scaled; whiskers extend to the farthest value within 1.5 times the interquartile range. **(i)** Tumor cells colored by cellular neighborhood (CN4, CN11, CN6). The box marks an exemplary 3 mm field containing tumor cells from each neighborhood. In that field, CD8+ T cells and granzyme B-positive (GrB+) cells (left), or checkpoint-positive and checkpoint-positive GrB+ cells (right), are highlighted in black over the same tumor cells, illustrating the different spatial distributions of the CD8 populations.

